# Hedgehog regulates Smoothened ciliary trafficking through a phosphorylation-SUMOylation-deubiquitination axis

**DOI:** 10.64898/2026.12.14.772693

**Authors:** Mengmeng Zhou, Yuhong Han, Bing Wang, Jin Jiang

**Author notes:** These two authors contribute equally (Mengmeng Zhou, Yuhong Han).

## Abstract

The Hedgehog (Hh) family of secreted proteins controls embryonic development and adult tissue homeostasis. Although the *Drosophila* and vertebrate Hh pathways diverge substantially–with vertebrate Hh signal transduction requiring the primary cilium whereas *Drosophila* Hh signaling occurs in cells lacking cilia–both systems depend on regulated trafficking of the GPCR-family protein Smoothened (Smo) to transduce the Hh signal. Here, we identify a conserved mechanism by which Fu/Ulk family kinases couple Hh stimulation to the SUMO pathway, thereby promoting Smo cell-surface accumulation in *Drosophila* and ciliary accumulation in mammalian cells. Mechanistically, Fu/Ulk kinases directly phosphorylate the intracellular C-terminal tail of Smo, priming CK1 to phosphorylate adjacent sites. These phosphorylation events promote Smo SUMOylation both by preventing deSUMOylating enzymes from binding to Smo and by stimulating SUMO conjugation at inverted phosphorylation-dependent SUMOylation motifs. We further demonstrate that Hh-induced SUMOylation promotes Smo ciliary accumulation by counteracting ubiquitination-dependent ciliary exit through recruitment of USP8, a deubiquitinase frequently mutated in Cushing’s disease. These findings reveal a conserved phosphorylation-SUMOylation-deubiquitination axis that controls Smo trafficking and suggest a potential link between altered Hh signaling and Cushing’s disease.

## Introduction

The Hedgehog (Hh) family of secreted proteins plays critical roles in embryonic development and adult tissue homeostasis in species ranging from insects to human (*1-4*). Not surprisingly, Aberrant Hh signaling activity has been implicated in a myriad of human disorders including birth defect and cancer (*5-7*). Hh acts through a largely conserved signal transduction pathway that culminates in the activation of latent transcription factors Cubitus interruptus (Ci)/Glioma-associated oncogene (Gli) proteins (*7, 8*). The core reception system for Hh signal constitutes a twelve-span transmembrane protein Patched (Ptc) that functions as the Hh receptor and a G-protein coupled receptor (GPCR)-family protein Smoothened (Smo) that functions as an obligated Hh signal transducer. Binding of Hh to Ptc alleviates its inhibition of Smo (*9-11*), leading to Smo phosphorylation and activation (*12*). Activated Smo then transduces the Hh signal through intracellular signaling complexes to convert Ci/Gli proteins from their repressor forms (Ci^R^/Gli^R^) to activator forms (Ci^A^/Gli^A^) (*13-22*).

In *Drosophila*, Smo is phosphorylated by multiple kinases including PKA, CK1, and Gprk2/GRK2, and phosphorylation promotes Smo cell surface accumulation and active conformation (*23-31*). PKA/CK1-mediated phosphorylation promotes Smo cell surface accumulation by antagonizing Smo ubiquitination (*32-37*). In mammals, Smo is phosphorylated by CK1 and GRK2, which promotes its ciliary localization and an active conformation (*38, 39*). Beside Hh-induced phosphorylation, additional post-translational modification (PTM) events exist in the regulation of Smo trafficking and activity (*37*).

Sumoylation is a covalent modification that controls many cellular, physiological, and pathological processes by regulating the fate of modified proteins, most of which are nuclear proteins including transcription factors and cofactors (*40-42*). Attachment of SUMO molecules to a target protein involves activation by a SUMO-activation enzyme (E1) and subsequent transfer by a SUMO-conjugating enzyme E2 (Ubc9). Sumoylation is a reversible process and removal of SUMO molecules (de-SUMOylation) from target proteins is accomplished by SUMO-specific isopeptidases, such as Ubiquitin-like protease 1 (Ulp1) in *Drosophila* and SENP family members in mammals (*41*). SUMOylation levels of protein substrates can be regulated by both internal and external stimuli that regulate the activity and/or localization of SUMO pathway enzymes (*43, 44*). SUMOylation can also be regulated by other PTMs including phosphorylation, ubiquitination and acetylation (*41, 43, 44*). Phosphorylation can enhance SUMOylation of some proteins including HSF1, MEF2, and PP5 (*45-47*), but inhibit SUMOylation of others such as IκBα, p53, c-Fos and c-Jun (*48-50*). However, the underlying mechanisms are still poorly understood except for the phosphorylation-dependent SUMOylation motif present in several proteins that could promote Ubc9 recruitment upon phosphorylation (*45, 46, 51*).

SUMOylation has been implicated in the regulation of several developmental pathways including TGFβ/BMP, Wnt and Hh pathways (*37, 52-61*). We and others have shown that Smo is SUMOylated in response to Hh stimulation in both *Drosophila* and mammalian cells, and that SUMOylation of Smo promotes its cell surface accumulation in *Drosophila* or ciliary localization in mammalian cells (*58, 59*). However, the mechanism by which Hh induces Smo SUMOylation is unknown. In addition, how SUMOylation promotes Smo ciliary localization has not been investigated.

Previous studies revealed that the Fu kinase promotes Smo cell surface accumulation and activity in a feedback mechanism (*62, 63*). Studies by one group suggested that Fu promoted Smo cell surface accumulation by antagonizing Cos2/PP4-mediated inhibition of Smo phosphorylation at PKA/CK1 sites (*63, 64*). However, another study argued that Fu promoted Smo cell surface accumulation by inducing Smo phosphorylation at multiple conserved Ser/Thr clusters near the Smo C-terminal region (Smo-CT) (*65*). However, it is unclear whether Fu can directly phosphorylate any of the C-terminal sites although physical association between Fu and Smo-CT has been observed (*29, 66, 67*). In addition, while Cos2/PP4-mediated inhibition of Smo phosphorylation could block cell surface accumulation of Smo by increasing its ubiquitination, internalization, and degradation (*32, 34, 35*), how Fu-mediated phosphorylation of Smo-CT promotes its cell surface accumulation has remained unexplored.

Here we provide evidence that Fu can directly phosphorylate Smo at multiple sites in the C-terminal region of Smo and that Fu-mediated phosphorylation promotes Smo SUMOylation and cell surface accumulation by 1) preventing the deSUMOylation enzyme Ulp1 from binding to Smo and 2) stimulating UBC9-mediated SUMOylation at an inverted phosphorylation-dependent SUMOylation motif. We further demonstrate that Sonic Hedgehog (Shh) induces SUMOylation of mammalian Smo via the Fu/Ulk family kinases Ulk3 and Stk36 through a similar dual mechanism. Finally, we show that Ulk3/Stk36-mediated SUMOylation promotes ciliary accumulation of Smo by recruiting USP8 to counteracting ubiquitination-dependent ciliary exit.

## Results

### Fu kinase activity is essential for Hh-induced Smo SUMOylation

The observations that both Hh-induced SUMOylation and Fu-mediated phosphorylation promoted Smo cell surface accumulation led us to test whether Fu regulates Smo cell surface localization by promoting its SUMOylation in response to Hh. S2 cells with endogenous Fu depleted by RNAi were transfected with a Myc-tagged Smo (Myc-Smo), Flag-tagged SUMO (Fg-SUMO), and SUMO enzymes (E1/E2/E3), and treated with Hh-conditioned medium (+Hh) or control medium (-Hh) (Fig. 1B). The knockdown efficiency was confirmed by the western blot analysis with a Fu antibody (Fig. 1B). The cell lysates were immunoprecipitated with a Myc antibody to pull down Myc-Smo, followed by western blot analysis with a Flag antibody to detect SUMO-conjugated Smo (see Methods). As shown in Fig. 1B, little if any SUMO was conjugate to Smo in the absence of Hh stimulation; however, treating cells with Hh-conditioned medium stimulated the conjugation of SUMO to Smo. Knockdown of endogenous Fu decreased the Hh-induced SUMOylation of Smo (Fig. 1B), suggesting that Fu facilitated Hh-induced SUMOylation of Smo.

**Figure 1.**
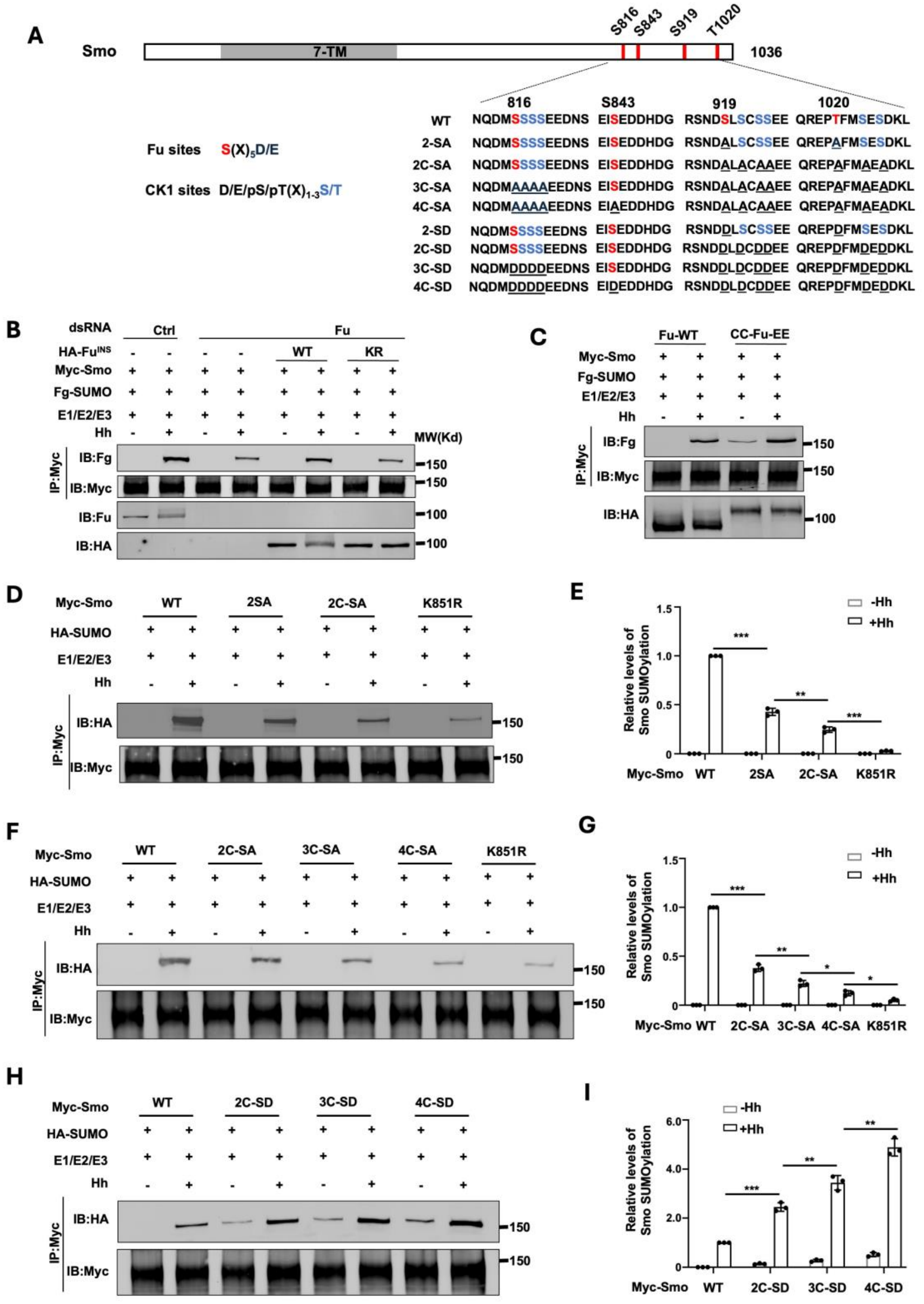
Hh induces Smo SUMOylation through Fu-mediated phosphorylation of Smo C-tail. (**A**) Schematic diagram of the *Drosophila* Smo showing the C-terminal Fu and CK1 phosphorylation sites color-coded in red and blue, respectively. The amino acid substitutions for individual Smo construct are indicated. (**B**) Western blot analysis of Hh-induced SUMOylation of Myc-Smo. S2 cells treated with control (Ctrl) or Fu dsRNA were transfected with the indicated constructs and treated with Hh-conditioned medium or control medium, followed by immunoprecipitation (IP) and immunoblot (IB) with the indicated antibodies. (**C**) Western blot analysis of Smo SUMOylation regulated by Fu. S2 cells were transfected with the indicated constructs and treated with Hh-conditioned medium or control medium, followed by IP and IB with the indicated antibodies. (**D-I**) Western blot analysis (**D, F, H**) and quantification (**E, G, I**) of Hh-induced SUMOylation of the indicated Smo constructs. The results in D, F and H are representatives of three independent experiments. Data are means ± S.D. *p<0.05, **p<0.01,***p<0.001 (Two-way ANOVA followed by Tukey’s multiple-comparisons test).

To determine whether the Fu-mediated SUMOylation of Smo requires its kinase activity. We introduced RNAi insensitive wild type (HA-Fu^INS^-WT) or kinase dead (HA-Fu^INS^-KR) form of Fu into Fu-depleted S2 cells that were co-transfected with Myc-Smo, Flag-SUMO, and E1/E2/E3. As shown in Fig. 1B, Fu^INS^-WT rescued Hh-induced Smo SUMOylation in Fu-depleted cells whereas Fu^INS^-KR failed to do so, suggesting that the kinase activity is necessary for Fu to support Hh-induced SUMOylation of Smo.

We next asked whether Fu-mediated phosphorylation sufficed to promote Smo SUMOylation in the absence of Hh stimulation. To do this, we transfected S2 cells with either wild type Fu (HA-Fu-WT) or a constitutively active form of Fu (HA-CC-Fu-EE)(*29, 68*), together with Myc-Smo, Flag-SUMO, and E1/E2/E3, and treated cells with Hh-conditioned medium or control medium. As shown in Fig. 1C, wild type Fu did not promote basal SUMOylation of Smo and SUMOylation of Smo only occurred upon Hh stimulation. By contrast, in cells transfected with CC-Fu^EE^, Flag-SUMO was conjugated to Myc-Smo in the absence of Hh, suggesting that constitutively active Fu could induce Smo SUMOylation by itself. However, CC-Fu^EE^-induced Smo SUMOylation was further increased upon Hh stimulation (Fig. 1C), implying Hh might employ additional mechanisms to stimulate Smo SUMOylation.

### Fu directly phosphorylates Smo C-terminal tail

A previous study identified four conserved clusters of Ser/Thr residues near the end of Smo C-terminal tail (Smo-CT) whose simultaneous mutations to non-phosphorated Ala attenuated Fu-mediated Smo phosphorylation as well as Hh-induced Smo cell surface accumulation (*65*). However, it is not clear whether any of these Ser/Thr residues can be directly phosphorylated by Fu. Our recent studies have identified Fu phosphorylation consensus sites as S/T(X)_5_D/E (*68-70*). We noticed that two of the four phosphorylation clusters in the Smo C-terminal region contain Fu consensus sites (S919 and T1020) whose phosphorylation can prime CK1 to phosphorylate adjacent sites (Fig. 1A; Fig.S1A).

To determine whether S919 and T1020 can be directly phosphorylated by Fu, we carried out *in vitro* kinase assays in which GST fusion proteins containing Smo fragments harboring these sites (GST-Smo_911-937_ and GST-Smo_1010-1036_) were incubated with the constitutively active CC-Fu^EE^ or a kinase dead CC-Fu^KR^ purified from insect cells. As shown in Fig. S1B and 1C, both GST-Smo_911-937_ and GST-Smo_1010-1036_ were effectively phosphorylated by CC-Fu^EE^ but not by the CC-Fu^KR^. These phosphorylation events were abolished by mutating the Fu consensus sites (S919A or T1020A) but not affected by mutating the adjacent CK1 consensus sites (S921A, S923A, S924A, S1023A, or S1025A). As expected, mutating both the Fu and CK1 consensus sites (4SA or 3SA) also abolished the phosphorylation of the corresponding GST-Smo fusion protein by Fu (Fig. S1B-C). These results demonstrate that Fu can directly phosphorylate Smo at S919 and T1020.

### Fu-mediated phosphorylation of Smo-CT is required for Hh-induced Smo SUMOylation

To determine whether Fu-mediated phosphorylation at S919 and T1020 is critical for Hh-induced Smo SUMOylation, we generated Myc-tagged Smo variants with the two Fu sites (S919/T1020) mutated to Ala (2SA) or both Fu sites and adjacent CK1 consensus sites (S921/S923/S924/S1023/S1025) mutated to Ala (2C-SA) and carried out cell based SUMOylation assays as described above. As shown in Fig. 1D-E, both 2SA and 2C-SA mutations reduced Hh-stimulated Smo SUMOylation in S2 cells with 2C-SA having a slightly more severe effect. Our previous study identified K851 as a major SUMO conjugation site in Smo (*58*). Compared with 2SA and 2C-SA, K851R caused a more dramatic reduction of Smo SUMOylation in response to Hh stimulation (Fig. 1D-E). The residual Hh-stimulated SUMOylation of Smo-2SA and Smo-2C-SA could be due to additional Fu-mediated phosphorylation event(s) that regulates Smo SUMOylation. However, mutating two additional clusters (S939/S940/S942/S945 and S951/S954/T956/S957) in the background of Smo-2C-SA did not further reduce Smo SUMOylation (Fig. S2A-B).

A previous Mass-Spectrometry mapping of phosphorylation events in Smo revealed that S816/S817/S818/S819 and S843 were among the phosphorylation sites in the Smo-CT from S2 cells treated with Hh-conditioned medium (*24*). We noticed that S816 falls into the consensus site for Fu and S817, S818, and S819 all fall into the CK1 consensus sites. To determine whether S816 can be directly phosphorylated by Fu, we carried out an *in vitro* kinase assay in which GST fusion proteins containing a Smo fragment from aa 808 to aa 834 (GST-Smo_808-834_) with wild type phosphorylation sites or individual SA mutations were incubated with immunopurified CC-Fu^EE^ or CC-Fu^KR^. As shown in Fig. S1D, GST-Smo_808-834_ was effectively phosphorylated by CC-Fu^EE^ but not by CC-Fu^KR^. This phosphorylation was not affected by S817A, S818A, or S819A mutation but was abolished S816A mutation or simultaneously mutating all four sites (4SA), suggesting that Fu can directly phosphorylate S816 *in vitro*. We speculated that S843 could also be directly phosphorylated by Fu as it falls into the extended Fu consensus sites: S/T(X)_4-6_D/E (*69, 70*). Indeed, *in vitro* kinase assay confirmed that Fu can directly phosphorylate S843 (Fig. S1E).

To determine whether phosphorylation at S816/S817/S818/S819 and/or S843 sites may affect Smo SUMOylation, we introduced S to A mutations at these sites in the background of Smo-2C-SA to generate Smo-3C-SA and Smo-4C-SA (Fig. 1A). Cell-based SUMOylation assay revealed that mutating these phosphorylation sites further reduced Hh-induced SUMOylation of Smo with Smo-4C-SA having the strongest effect (Fig. 1F-G).

To determine whether phosphorylation at the C-terminal sites is sufficient to promote Smo SUMOylation, we generated a series of phospho-mimetic Smo variants, 2C-SD, 3C-SD, and 4C-SD, which harbor increasing number of Fu/CK1 sites converted to acidic residues (Fig. 1A). Myc-tagged phospho-mimetic Smo variants were transfected with HA-tagged SUMO (HA-SUMO), and SUMO enzymes into S2 cells and treated with Hh-conditioned medium or control medium. As shown in Fig. 1H-I, phospho-mimetic mutations in Smo progressively induced its SUMOylation in the absence of Hh with Smo-4C-SD exhibited the highest constitutive SUMOylation. However, phospho-mimetic mutations of Smo, even with all four phosphorylation clusters converted to acidic residues (Smo-4C-SD), did not conferred its full SUMOylation as Hh still stimulated their SUMOylation (Fig. 1H-I), suggesting additional mechanism(s) may be involved in the regulation of Smo SUMOylation.

### Fu-mediated phosphorylation regulates Smo cell surface accumulation and activity

Hh-induced SUMOylation of Smo promotes its cell surface accumulation and optimal Hh pathway activity (*58, 59*). If Fu-mediated phosphorylation of Smo is required for its SUMOylation, one would expect that mutating Fu phosphorylation sites on Smo should affect its cell surface accumulation and Hh pathway activity. We therefore examined how mutating the Fu phosphorylation sites in Smo affects Hh pathway activity both *in vitro* and *in vivo*. To monitor the Hh pathway activity conferred by Smo variants *in vitro*, we carried out dual-luciferase assays using a *ptc-luciferase* (*ptc-luc*) reporter gene in Cl8 cells (*71*). To avoid the interference by the endogenous Smo, Smo was depleted from Cl8 cells by dsRNA targeting the 5’ UTR of endogenous Smo (*19*). Smo-depleted Cl8 cells were transfected with either the wild type or phosphorylation-deficient forms of Smo, the *ptc-luc* reporter, and a renilla-luciferase as an internal control. The transfected cells were treated with Hh-conditioned or control medium for 12 hours, followed by dual-luciferase assays. As shown in Fig. 2A, Smo RNAi abolished Hh-induced *ptc-luc* expression. Re-introducing Smo-WT increased both the basal and Hh-induced *ptc-luc* expression (Fig. 2A). Re-introducing phosphorylation-deficient Smo variants induced less *ptc-luc* expression compared Smo-WT with Smo-4C-SA exhibiting weakest activity, followed by Smo-3C-SA, Smo-2C-SA, and Smo2SA (Fig. 2A), suggesting that blocking phosphorylation at the Fu/CK1 sites attenuated Smo activity. On the other hand, phospho-mimetic Smo variants exhibited higher activity than Smo-WT both in the absence and in the presence of Hh, with Smo-4C-SD exhibiting the highest activity (Fig. 2B).

**Figure 2.**
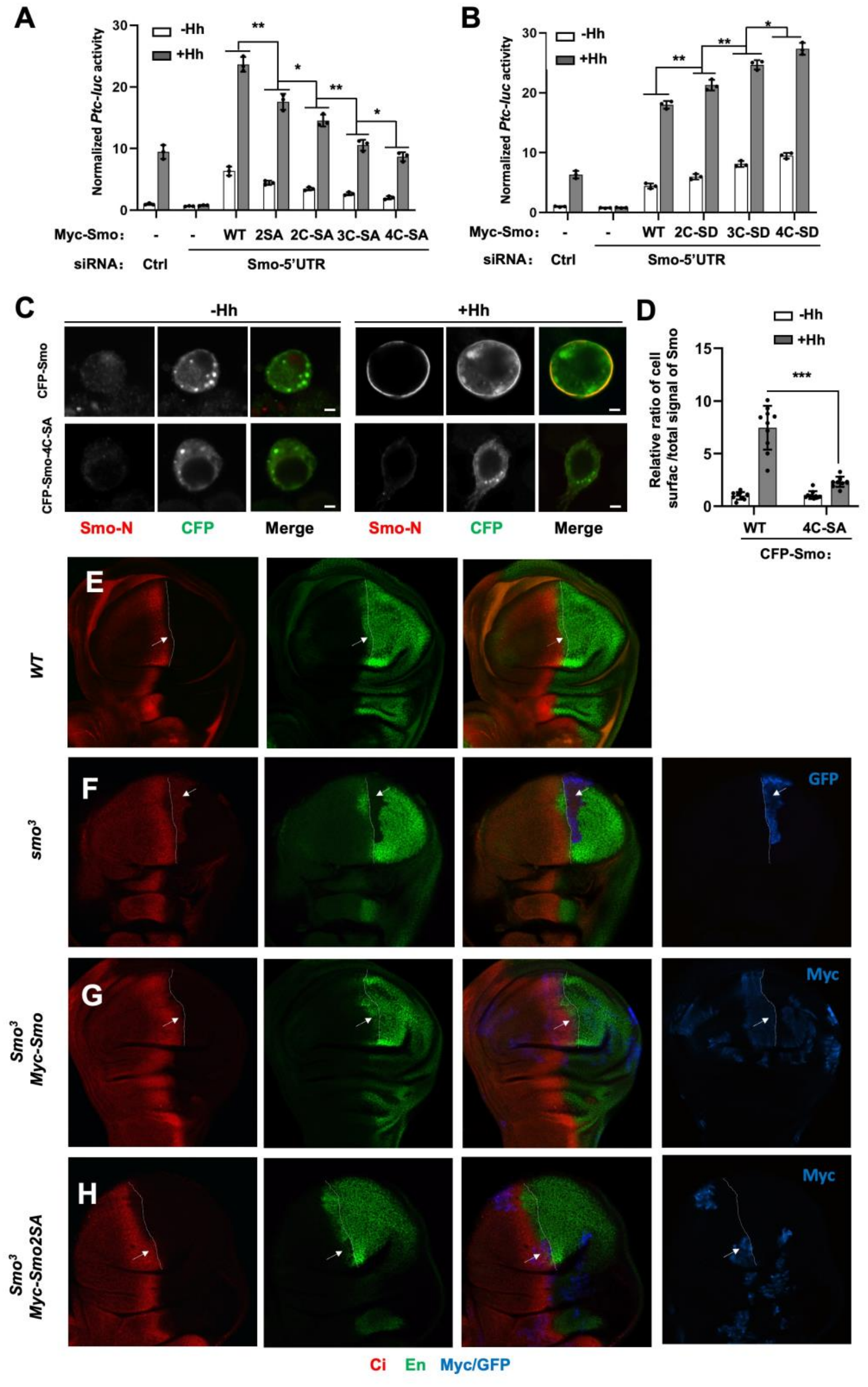
Fu-mediated phosphorylation of Smo regulates Smo cell surface accumulation and optimal Hh pathway activity. (**A, B**) *ptc-luciferase* reporter assay. S2 cells treated with control(Ctrl) or Smo dsRNA targeting the 5′ UTR of endogenous *smo* are transfected with wild-type (WT) Myc-Smo or the indicated Smo variants in the present or absent Hh-conditioned medium. Data are means ± S.D. \**p*<0.05, \*\**p*<0.01 (Two-way ANOVA followed by Tukey’s multiple-comparisons test). (**C, D**) Representative images (**C**) and quantification (**D**) of cell surface localization of CFP-Smo-WT and CFP-Smo-4C-SA in S2 cells treated with or without Hh conditioned medium. Cell surface Smo was visualized by immunostaining with an antibody against the Smo extracellular N-terminal domain (Smo-N; red) before membrane permeabilization, whereas CFP fluorescence (green) indicates total Smo signal. The results in C are representatives of three independent experiments. *n*=10 cells for each experimental condition in D. Data are means ± S.D. *p*<0.05, \**p*<0.01, \*\**p*<0.001 (Student’s *t*-test). Scale bars, 2 μm. (**E-H**) Wing imaginal discs of wild-type (**E**) or containing *smo*^3^ mutant clones without rescue (**F**) or rescued with Myc-Smo-WT (**G**) or Myc-Smo-2SA (**H**) were immunostained to visualize Ci (red), En (green), and Myc/GFP (blue). GFP was used to identify *smo*^3^ mutant clones, and anti-Myc staining was used to detect the indicated Myc-Smo constructs.

To determine how Fu/CK1-mediated phosphorylation affects Smo cell surface expression, Smo-depleted Cl8 cells were transfected with GFP-tagged wild type (WT) or phosphorylation-deficient (4C-SA) Smo and treated with either Hh-conditioned medium or control medium. Transfected cells were immunostained with an anti-SmoN antibody under non-cell permeable condition to detect cell surface Smo while the total Smo levels were monitored by the GFP signals. As shown in Fig. 2C-D, Hh induced cell surface accumulation of GFP-Smo-WT; however, the cell surface level of GFP-Smo-4C-SA was reduced compared with that of GFP-Smo-WT in the presence of Hh, suggesting phosphorylation at the Fu/CK1 sites promotes Smo cell surface expression in response to Hh stimulation.

A previous study showed that a Smo variant that carries S to A mutations of S816/S817/S818/S819/S843 exhibits reduced activity in wing imaginal discs compared with wild type Smo (*72*), suggesting that phosphorylation at these phosphorylation sites promotes Smo activation. To determine whether phosphorylation of Smo by Fu on the other sites (S919 and T1020) is also required for optimal Hh pathway activation, we generated transgenic flies expressing *UAS-Myc-Smo-2SA* (S919A/T1020A) using the *attp* system (*73*) so that *UAS-Myc-Smo-2SA* and *UAS-Myc-Smo-WT* are expressed at comparable levels because they are inserted into the same genomic locus. In wing imaginal discs, posterior (P) compartment cells express Hh whereas anterior (A) compartment cells express Ci; as a consequence, A-compartment cells near the A/P boundary respond to Hh and activate Hh target genes including *engrailed* (*en*), which is induced by high levels of Hh (arrows in Fig. 2E) (*74-76*). Mutant clones for a *smo* null allele, *smo^3^*, generated near the A/P boundary lost *en* expression (arrows in Fig. 2F). Of note, these *smo* mutant cells were originated from the A-compartment because they express Ci but were excluded from the A-compartment due to the loss of Hh-induced cell affinity required for their segregation from P-compartment cells (*77*). We then employed the MARCM system to generate *smo^3^* clones in which *UAS-Myc-Smo-WT* or *UAS-Myc-Smo-2SA* was expressed using a weak Gal4 driver *C765* (*19*). As shown in Fig 2G, *C765>Myc-Smo-WT* rescued *en* expression in *smo* mutant cells located near the A/P boundary. By contrast, *smo* mutant cells expressing Myc-Smo-2SA failed to fully rescue *en* expression (Fig. 2H), suggesting that phosphorylation of Smo by Fu on S919 and T1020 is required for the optimal Hh pathway activation.

### Fu-mediated phosphorylation promotes Smo SUMOylation by releasing Ulp1 from Smo

Previous studies have shown that Ulp1 forms a complex with Smo to prevent Smo SUMOylation in the absence of Hh whereas Hh induces Ulp1 dissociation from Smo, allowing Smo to be SUMOylated (*58, 59*). Our Co-IP experiments showed that Hh-induced dissociation of Ulp1-Smo complex was greatly inhibited by Fu RNAi (Fig. 3A), suggesting that Hh inhibits the formation of Ulp1-Smo complex through Fu.

**Figure 3.**
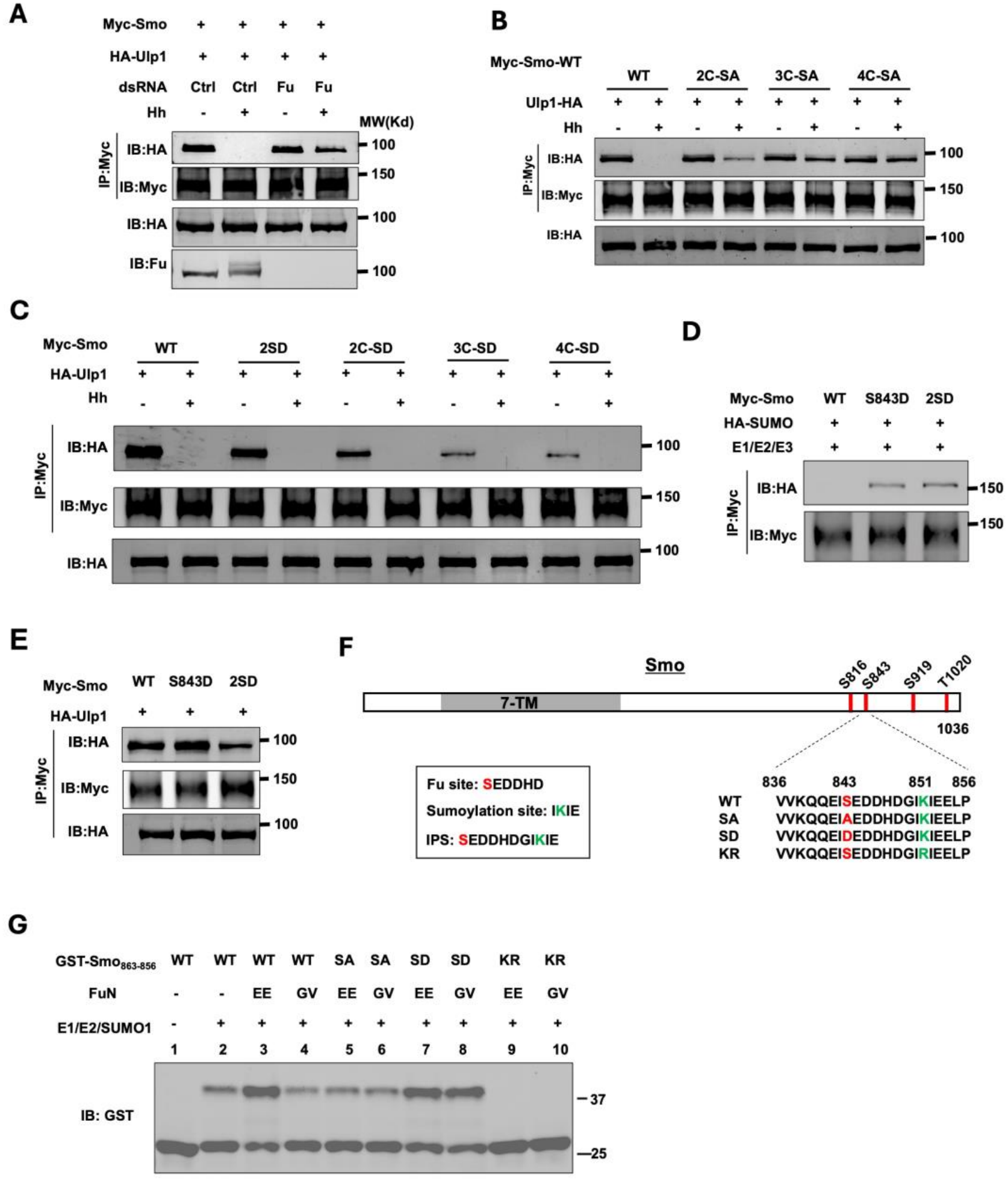
Fu regulates Smo SUMOylation through a dual mechanism. (**A**) Western blot analysis of Ulp1 bound to Smo. S2 cells treated with control (Ctrl) or Fu dsRNA were transfected with Myc-Smo and HA-Ulp1 constructs and treated with or without Hh-conditioned medium, followed by immunoprecipitation (IP) and immunoblot (IB) with the indicated antibodies. (**B**, **C**) Western blot analysis of Ulp1 bound to Smo variants. S2 cells were transfected with HA-Ulp1 and wild-type Smo (WT), phospho-deficient (**B**) or phosphor-mimetic (**C**) Smo variants and treated with or without Hh conditioned medium, followed by IP and IB with the indicated antibodies. (**D**) Western blot analysis of Smo SUMOylation. S2 cells were transfected with the indicated constructs, followed by IP and IB with the indicated antibodies. (**E**) Western blot analysis of Ulp1 bound to the indicated Smo constructs. S2 cells were transfected with HA-Ulp1 and WT or phospho-mimetic Smo variants, followed by IP and IB with the indicated antibodies. (**F**) Schematic diagram of *Drosophila* Smo showing the location and amino acid sequence of an inverted phosphorylation-dependent SUMOylation motif surrounding Fu phosphorylation site S843 and the SUMO acceptor site K851. Amino acid substitutions for the indicated SmoC constructs are shown. (**G**) *in vitro* kinase assay using the indicated GST-SmoC_863-956_ fusion proteins and either WT, constitutively active (EE), or kinase-dead (GV) Fu kinase domain (FuN), followed by *in vitro* SUMOylation assay with E1 and E2 enzymes and SUMO1. SUMOylated GST-SmoC_863-956_ fusion proteins (up bands) were detected by a GST antibody.

To determine whether Fu inhibits Ulp1 binding to Smo by directly phosphorylating Smo, S2 cells were cotransfected with HA-tagged Ulp1 and Myc-tagged wild type (WT) or Smo variants that carry mutations in different Fu/CK1 phosphorylation sites (2C-SA, 3C-SA, and 4C-SA). Transfected cells were treated with Hh-conditioned medium or control medium, followed by Co-IP experiments to determine the amount of Ulp1 pulled down by Smo. As shown in Fig. 3B, mutating the Fu/CK1 sites prevented the dissociation of Ulp1 from Smo upon Hh stimulation with 3C-SA and 4C-SA exhibiting stronger effects than 2C-SA.

To determine whether Fu/CK1-mediated phosphorylation of Smo is sufficient to dissociate Ulp1 from Smo, we examined the interaction between Ulp1 and phospho-mimetic Smo variants (2C-SD, 3C-SD, and 4C-SD) by carrying out Co-IP experiments. As shown in Fig. 3C, the phospho-mimetic mutations inhibited Ulp1 binding to Smo in the absence of Hh with 3C-SD and 4C-SD inhibiting Ulp1 binding more potently than 2C-SD in the absence of Hh. However, unlike Hh stimulation, these phospho-mimetic mutations did not completely abolish Ulp1 and the residue binding to Ulp1 to these Smo variants was inhibited by Hh, suggesting that Hh could inhibit Ulp1 binding to Smo through additional mechanism(s).

We considered the possibility that phosphorylation of Ulp1 by Fu might contribute to its dissociation from Smo. Ulp1 contains two clusters of Fu/CK1 consensus sites (Fig. S3A); however, phosphor-mimetic mutations of these sites in HA-Ulp1 (HA-Ulp1-SD) did not affect its binding to either Smo-WT or Smo-3C-SD, and its binding to Smo was abolished by Hh similarly to HA-Ulp1-WT (Fig. S3B), suggesting that these Fu/CK1 consensus sites, if phosphorylated, do not regulate the interaction between Ulp1 and Smo. We also considered the possibility that Hh could stimulate SUMOylation of Smo through other kinases. Our previous study showed that Gilgamesh(Gish)/CK1γ phosphorylates a membrane proximal S/T cluster (CLII) in Smo-CT to promote optimal Smo activation through an unknown mechanism (*31*); however, mutating the Gish phosphorylation sites on Smo-CT to either Ala (CLII-SA) or Asp (CLII-SD) did not affect Smo SUMOylation (Fig. S4).

### Phosphorylation of Smo at S843 stimulates its SUMOylation at K851

We noticed that 4C-SD and 3C-SD mutations inhibit Ulp1/Smo association to a similar degree (Fig. 3C), even though 4C-SD promotes Smo SUMOylation more potently than 3C-SD (Fig. 1H), implying that 4C-SD may stimulate SMO SUMOylation through a different mechanism(s). To confirm this, we generated S843D mutation, which is included in 4C-SD but not in 3C-SD. Interestingly, S843D stimulated SMO SUMOylation similar to 2SD in the absence of Hh (Fig. 3D); however, unlike 2SD, which inhibits Ulp1 binding to Smo, S843D does affect Ulp1 binding to Smo in the absence of Hh (Fig. 3E). These results suggest that Fu-mediated phosphorylation at S843 stimulates Smo SUMOylation through a mechanism distinct from inhibiting the association of Ulp1with Smo.

Phosphorylation can stimulate UBC9-mediated SUMOylation on an adjacent residue within the so-called phosphorylation-dependent-SUMOylation motif (PDSM): **K**X(4)pS/T (*45, 46, 51*), or an inverted phosphorylation-dependent SUMOylation motif (IPS): pS/TX(4)**K** (*60*). In the case of IPS, the spacing between the SUMO acceptor site and the phosphorylation residue appears to be flexible with X=4 for Fu and Ulk3 and X=6 for Ulk4 (*60, 61*). We noticed that S843 is adjacent to the previously identified SUMOylation site K851 (Fig. 3F) (*58*), raising the possibility that phosphorylation at S843 may stimulate the SUMOylation at K851. To test this hypothesis, we carried out *in vitro* SUMOylation experiments in which GST fusion proteins carrying either a wild type Smo C-tail fragment from aa 836-856 (GST-Smo_836-856_) or its variants with mutations in either the Fu phosphorylation site (SA or SD in Fig. 3F) or the SUMO site (KR in Fig. 3F) were subjected to phosphorylation by either the constitutively active (EE) or kinase dead (GV) Fu kinase domain (FuN), followed by *in vitro* SUMOylation assay using recombinant E1/E2/SUMO1. As shown in Fig. 3G, Fu-mediated phosphorylation of GST-SmoC_836-856_ greatly enhanced its SUMOylation (lanes 2-4), which was abolished by the S843A mutation (lanes 5-6). On the other hand, the S843D mutation stimulated the SUMOylation of GST-SmoC_836-856_ regardless the presence or absence of Fu-mediated phosphorylation (lanes 7-8; Fig. 3G). Finally, the K851R mutation abolished both the basal and phosphorylation stimulated SUMOylation of GST-SmoC_836-856_. Taken together, these results demonstrate that Fu-mediated phosphorylation at S843 stimulates SUMOylation at K851.

### Ulk3 and Stk36 promote SUMOylation and ciliary localization of mammalian Smo

Our previous study revealed that Shh-induced SUMOylation of mammalian Smo (mSmo) promotes its ciliary accumulation and Shh pathway activity (*58*); however, how Shh stimulates mSmo SUMOylation and how SUMOylation promotes mSmo ciliary accumulation have remained unexplored. The observation that Hh induces *Drosophila* Smo (dSmo) SUMOylation through Fu-mediated phosphorylation of Smo C-tail promoted us to determine whether mSmo SUMOylation is regulated through a conserved mechanism.

In the mammalian Hh pathway, two Fu family kinases Ulk3 and Stk36 act in parallel to transduce Hh signal downstream of mSmo, leading to Gli activation (*68, 70*). Therefore, we carried out cell-based SUMOylation experiments in either wild type (WT) or Ulk3/Stk36 double knockout (DKO) NIH3T3 cells (*68*). These cells were transfected with Myc-tagged mSmo (Myc-Smo) and HA-tagged SUMO (HA-SUMO2) and treated with recombinant Shh-N, followed by western blot analysis of HA-SUMO2 conjugation to Myc-Smo. As shown in Fig. 4A-B, Shh stimulated mSmo SUMOylation in NIH3T3-WT cells but not in NIH3T3-DKO cells. Introducing wild type Ulk3/Stk36, but not their kinase dead forms (Ulk3-K139R/Stk36-K33R)(*68*), restored Shh-induced mSmo SUMOylation in DKO cells (Fig. 4A-B). These results demonstrate that Ulk3 and Stk36 mediate Shh-stimulated SUMOylation of mSmo through their kinase activity.

**Figure 4.**
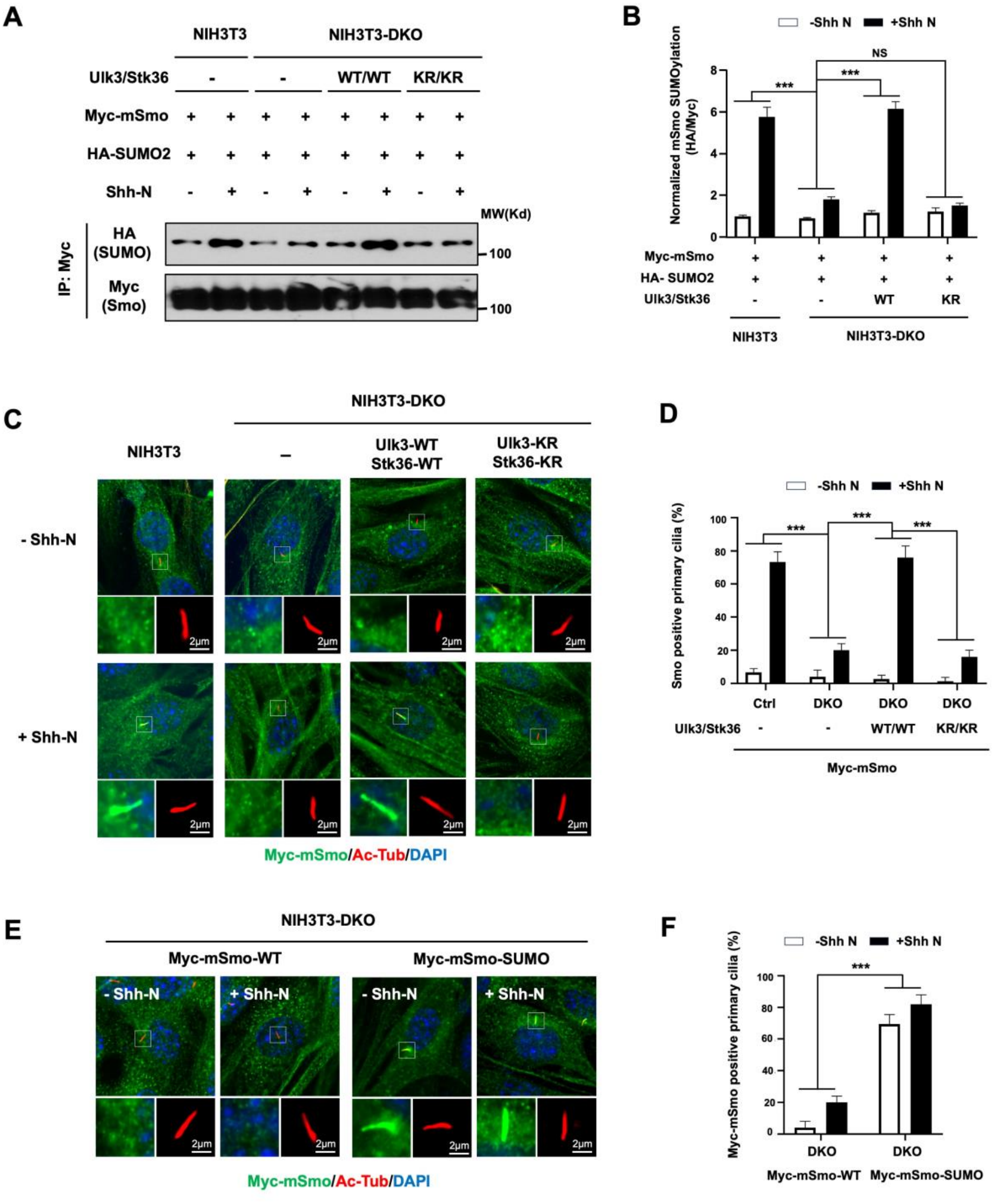
Shh induces SUMOylation and ciliary accumulation of mSmo through Ulk3 and Stk36. (**A, B**) Western blot analysis (**A**) and quantification (**B**) of Shh-induced Smo SUMOylation in NIH3T3 cells. Control or Ulk3/Stk36 double-knockout (DKO) cells expressing the indicated Ulk3/Stk36 rescue constructs were transfected with the indicated Myc-mSmo constructs and HA-SUMO2, treated with or without Shh-N, followed by immunoprecipitation (IP) and immunoblot (IB) with the indicated antibodies. The levels of mSmo SUMOylation were normalized to the amounts of immunoprecipitated Myc-mSmo (**B**). (**C, D**) Representative images (**C**) and quantification (**D**) of ciliary Myc-mSmo in control or Ulk3/Stk36 DKO cells expressing the indicated Ulk3/Stk36 constructs and treated with or without Shh-N. Myc-mSmo, primary cilia, and nuclei were visualized by staining for Myc (green), acetylated tubulin (red), and DAPI (blue), respectively. (**E, F**) Representative immunofluorescence images (**E**) and quantification (**F**) of the ciliary localization of Myc-mSmo-WT and Myc-mSmo-SUMO fusion protein in Ulk3/Stk36 DKO cells treated with or without Shh-N. Myc-Smo, primary cilia, and nuclei were visualized by staining for Myc (green), acetylated tubulin (red), and DAPI (blue), respectively. The results in A, C and E are representatives of three independent experiments. *n*=75 cells for each experimental condition in D and F. Data are means ± SD from three independent experiments. NS (not significant) *P ≥ 0.05*, \*\*\**p*<0.001 (Two-way ANOVA followed by Dunnett’s multiple-comparisons test).

Shh-induced SUMOylation is required for mSmo ciliary accumulation and optimal pathway activity (*58*). Consistent with the observation that Shh-induced SUMOylation mSmo is mediated by Ulk3 and Stk36, Shh-induced ciliary accumulation of mSmo was reduced in NIH3T3-DKO cells (Fig. 4C-D). Introducing the wild type but kinase dead Ulk3/Stk36 rescued Shh-induced ciliary accumulation of mSmo in NIH3T3-DKO cells (Fig. 4C-D). In addition, fusion of a SUMO moiety to the C-terminus of mSmo (mSmo-SUMO) also restored ciliary accumulation of mSmo in NIH3T3-DKO cells (Fig. 4E-F). Taken together, these results suggest that Ulk3 and Stk36 mediate Shh-induced mSmo SUMOylation and ciliary accumulation in a manner depending on their kinase activity.

### Phosphorylation of mSmo by Ulk3/Stk36 promotes mSmo SUMOylation

mSmo contains multiple Fu/Ulk consensus sites including T557 and S777 (Fig. 5A). We focused on these two sites because phosphorylation at these sites can prime CK1 to phosphorylate adjacent sites (S559 and T779) (Fig. 5A), which appears to be a common theme for the functionally relevant Fu/Ulk phosphorylation sites (*60, 61, 68-70*). To determine whether phosphorylation of these cluster of S/T residues is required for Shh-induced SUMOylation of mSmo, we generated mSmo variants with T557/S559 (TSA1), S777/T779 (TSA2) or both clusters (2TSA) mutated to Ala (Fig. 5A). The effect of these mutations on mSmo SUMOylation was examined in cell-based assays as described in Fig. 4A. As shown in Fig. 5B, both TSA1 and 2TSA abolished Shh-stimulated mSmo SUMOylation whereas TSA2 had no detectable effect, suggesting that phosphorylation at T557/S559 plays an essential role in mediating Shh-stimulated SUMOylation of mSmo.

**Figure 5.**
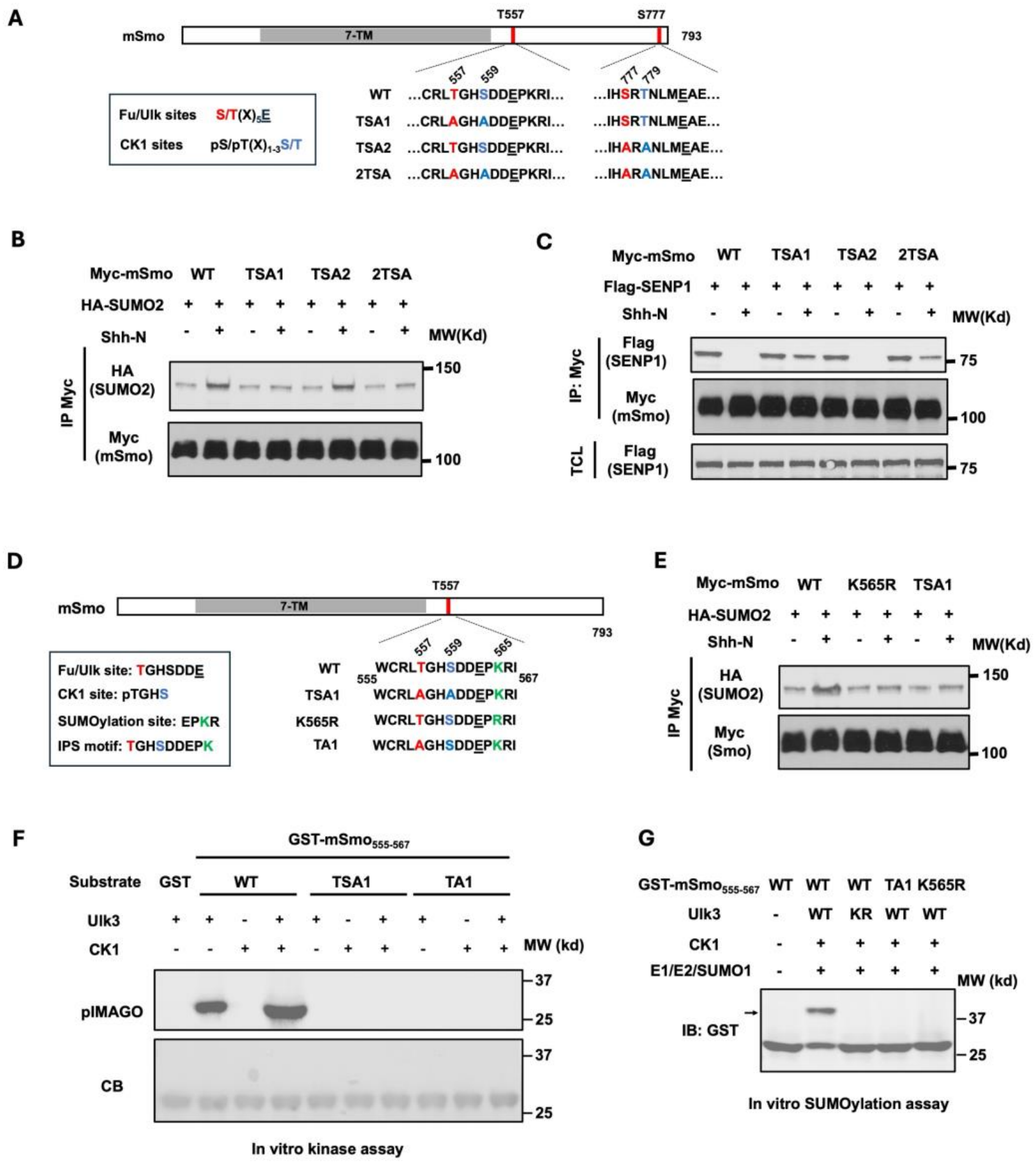
Ulk3/Stk36-mediated phosphorylation of mSmo is essential for its Shh-stimulated SUMOylation. (**A**) Schematic diagram of mouse Smo (mSmo) showing the putative Fu/Ulk phosphorylation sites and adjacent CK1 sites in its C-terminal tail. The amino acid substitutions for individual mSmo constructs are indicated. (**B**) Western blots analysis of the Shh-induced mSmo SUMOylation. NIH3T3 cells expressing HA-SUMO2 and wild-type (WT) Myc-mSmo or the indicated phosphorylation-deficient Myc-mSmo variants were treated with or without Shh-N, followed by immunoprecipitation (IP) and immunoblot (IB) with the indicated antibodies. (**C**) Western blot analysis of SENP1 bound to mSmo. NIH3T3 cells were transfected with Flag-SENP1, and the indicated Myc-mSmo variants were treated with or without Shh-N, followed by IP and immunoblot IB with the indicated antibodies. (**D**) Schematic diagram showing the inverted phosphorylation-dependent SUMOylation motif (IPS) in mSmo C-terminal tail. The amino acid substitutions for individual GST-mSmo_555-567_ constructs are shown. (**E**) Western blots analysis of Shh-induced SUMOylation of the indicated mSmo constructs. (**F**) *In vitro* kinase assay using the indicated GST-mSmo_555-567_ fusions as substrates and Ulk3/CK1 as kinases. Phosphorylation of GST-mSmo_555-567_ was detected using the pIMAGO system, and the levels of the GST fusion proteins were determined by Coomassie Blue (CB) staining. (**G**) *in vitro* kinase assay with the indicated GST-mSmo_555-567_ fusions and Ulk3/CK1, followed by *in vitro* SUMOylation assay in the presence or absence of the SUMO E1 and E2 enzymes and SUMO1. Arrow indicates the SUMO conjugated GST-mSmo_555-567_.

Because Hh induced dSmo SUMOylation via Fu-mediated inhibition Ulp1 binding to dSmo, we asked whether Ulk3/Stk36-mediated phosphorylation of mSmo also inhibited the binding of mammalian deSUMOylation enzyme SENP1 to mSmo by carrying out Co-IP experiments. NIH3T3 cells were transfected with Flag-tagged SENP1 (Fg-SENP1) and Myc-tagged wild type or phosphorylation deficient mSmo, and treated with or without recombinant Shh-N. As shown in Fig. 5C, Shh induced dissociation of Fg-SENP1 from Myc-mSmo-WT after Shh treatment, which is attenuated by TSA1 or 2TSA but not affected by TSA2 mutation, suggesting that Ulk3/Stk36-mediated phosphorylation at T557/S559 inhibits SENP1 binding to mSmo, which may contribute, at least in part, to the increased mSmo SUMOylation upon stimulation.

### Phosphorylation of mSmo at T557/S559 promotes its SUMOylation at K565

Although our previous study showed that Shh stimulates mSmo SUMOylation (*58*), the critical SUMOylate site(s) on mSmo has not been identified. SUMOylation sites have consensus motifs: ψ<u>K</u>xE/D and E/DxKψ (inverted site), where ψ is a large hydrophobic amino acid and x could be any amino acid (*78*). These SUMOylation consensus sites were not found in mSmo (*58*); however, inspection of mSmo sequence identified several imperfect SUMOylation consensus sites including K565 that is close to T557/S559 (Fig. 5D). The arrangement of the putative SUMO and phosphorylation sites resemble the IPS motif identified in Fu/Ulk3/Ulk4 (Fig. 5D)(*60, 61*), raising an interesting possibility that phosphorylation at T557/S559 may stimulate SUMOylation at K565 by UBC9. To test this hypothesis, we generated a Smo variant that carried K565R mutation. Cell based SUMOylation assay indicated that K565R nearly abolished Shh-stimulated SUMOylation without affecting basal SUMOylation of mSmo (Fig. 5E).

To demonstrate that phosphorylation at T557/S559 promotes SUMOylation at K565 by UBC9, we carried out *in vitro* SUMOylation experiments in which GST fusion proteins carrying either a wild type mSmo C-tail fragment from aa 553-567 (GST-mSmo_553-567_) or its variants with mutations in either the Fu/Ulk/CK1 phosphorylation sites (TA1 or TSA1) or the SUMO site (K565R) were subjected to *in vitro* kinase assays with immunopurified Ulk3 and recombinant CK1, followed by *in vitro* SUMOylation assay using the recombinant E1 and E2 enzymes and SUMO1. The *in vitro* kinase assay shown in Fig. 5F confirmed that phosphorylation at T557 primes phosphorylation at S559 by CK1. The *in vitro* SUMOylation assay revealed that Ulk3/CK1-mediated phosphorylation of GST-mSmo_553-567_ at T557/S559 stimulated its SUMOylation at K565 (Fig. 5G).

### K565 SUMOylation regulates mSmo ciliary localization and activity

To determine whether K565 SUMOylation is required for Shh-induced mSmo ciliary localization, we examined the ciliary localization of mSmo-K565R, mSmo-TSA1, and mSmo-WT side by side. Shh-induced ciliary localization of mSmo-K565 was significantly reduced compared to mSmo-WT, mirroring the reduction in mSmo-TSA1 ciliary localization (Fig. 6A-B), suggesting that Ulk3/Stk36-mediated phosphorylation at T557/S559 regulates mSmo ciliary trafficking mainly through inducing mSmo SUMOylation at K565.

**Figure 6.**
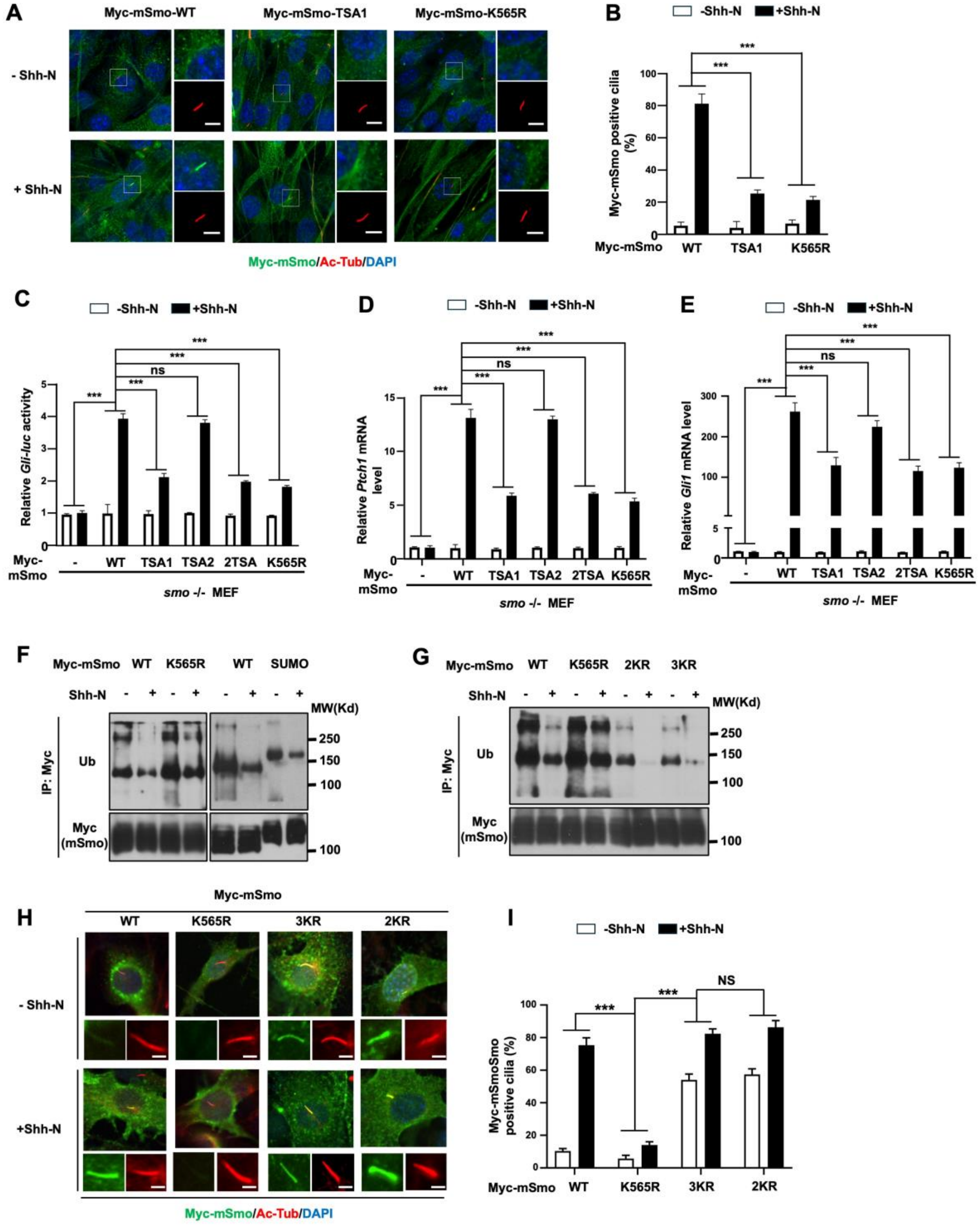
Phosphorylation-dependent SUMOylation promotes mSmo ciliary localization and activity by antagonizing its ubiquitination. (**A, B**) Representative images (**A**) and quantification (**B**) of ciliary localization of Myc-mSmo-WT, Myc-mSmo-TAS1, or Myc-mSmo-K565R in NIH3T3 cells treated with or without Shh. Myc-mSmo, primary cilia, and nuclei were visualized by immunostaining for Myc (green), acetylated tubulin (Ac-Tub; red), and DAPI (blue), respectively. *n*=75 cells for each experimental condition were counted. Data are means ± SD from three independent experiments. \*\*\**p*<0.001 (Two-way ANOVA followed by Dunnett’s multiple-comparisons test). Scale bars, 2 μm. (**C**) *Gli-luciferase* reporter assay in *smo*^-/-^ MEFs expressing WT mSmo or the indicated mSmo variants and treated with or without ShhN. (**D**, **E**) Relative *Ptch1* (**D**) and *Gli1* (**E**) mRNA levels measured by RT-qPCR in *smo*^-/-^ MEFs expressing the indicated mSmo constructs and treated with or without Shh. The results in C-E are representatives of three independent experiments. NS *P ≥ 0.05*, \*\*\**p*<0.001 (Two-way ANOVA followed by Dunnett’s multiple-comparisons test). (**F, G**) Western blot analysis of mSmo ubiquitination. NIH3T3 cells expressing the indicated mSmo constructs were treated with or without Shh-N, followed by immunoprecipitation (IP) and immunoblot (IB) with the indicated antibodies. (**H, I**) Representative images (**H**) and quantification (**I**) of the ciliary localization of the wild-type and indicated mSmo variants in NIH3T3 cells treated with or without Shh-N. *n*=75 cells for each experimental condition were counted. Data are means ± SD from three independent experiments. NS *P ≥ 0.05*, \*\*\**p*<0.001 (Two-way ANOVA followed by Tukey’s multiple-comparisons test). Scale bars, 2 μm.

To determine whether Ulk3/Stk36-mediated K565 SUMOylation affects Shh pathway activity, we compared the activity of phosphorylation- or SUMOylation-deficient mSmo with that of mSmo-WT. *Smo-/-* MEF cells transfected with WT, TSA1, TSA2, 2TSA, or K565R Smo constructs were cultured in the absence or presence of recombinant Shh-N, followed by *Gli-luc* reporter assay or RT-PCR to examine the expression of Gli1 and Ptch1. Consistent with their effects on mSmo SUMOylating, TSA1, 2TSA, and K565R significantly reduce Shh-induced expression of *Gli-luc*, *Ptch1* and *Gli1* whereas Smo-TSA2 behaves like Smo-WT (Fig. 6C-E), suggesting that phosphorylation-stimulated mSmo SUMOylation at K565 is required for optimal Shh pathway activation.

### SUMOylation promotes mSmo ciliary accumulation by antagonizing its ubiquitination

Previous studies suggested that ciliary level of mSmo is regulated by ubiquitination via a Patched1-bound E3 ubiquitin ligase, which promotes mSmo ciliary exit (*79-81*). Because SUMOylation promotes cell surface accumulation of dSmo by antagonizing its ubiquitination (*58*), we speculated that SUMOylation may also antagonize mSmo ubiquitination to promote its ciliary accumulation. Accordingly, inhibition of Shh-induced SUMOylation of mSmo results in elevated ubiquitination of mSmo in the presence of Shh, preventing ciliary accumulation of mSmo by promoting its ciliary exit. To determine whether SUMOylation of mSmo inhibits its ubiquitination, we carried out cell-based ubiquitination experiments to measure the ubiquitin conjugation level of mSmo-WT, mSmo-K565R, and mSmo-SUMO in the absence or presence of Shh. As shown in Fig. 6F, Shh stimulation diminished ubiquitination of mSmo-WT; however, Shh-mediated inhibition of mSmo-K565R ubiquitination was less effective compared with that of mSmo-WT. On the other hand, mSmo-SUMO was less ubiquitinated than mSmo-WT in the absence of Shh and its ubiquitination was further reduced upon Shh treatment. These results suggest that Shh inhibits mSmo ubiquitination at least in part through inducing its SUMOylation.

A previous study identified K444 and K448 as two major ubiquitination sites in mSmo (*79*). To determine whether Shh-induced SUMOylation inhibits its ubiquitination at K444/K448, we introduced K to R mutations (K444R/K448R) into either mSmo-WT (mSmo-2KR) or mSmo-K565R (mSmo-3KR). Compared with mSmo-K565R whose ubiquitination persisted in the presence of Shh, mSmo-3KR exhibited diminished ubiquitination in the absence or presence of Shh and behaved similarly to mSmo-2KR (Fig. 6G), suggesting that Shh-induced SUMOylation of mSmo at K565 inhibits its ubiquitination on K444/K448.

To determine whether the K565R mutation impairs Shh-induced mSmo ciliary accumulation owing to persistent ubiquitination on K444/K448, we examined ciliary localization of mSmo-2KR and mSmo-3KR and compared with that of mSmo-WT and mSmo-K565R. Consistent with the previous finding, K444R/K448R resulted in constitutively mSmo ciliary accumulation in the absence of Shh (Fig. 6H-I). As expected, K444R/K448R not only rescued the ciliary localization defect of mSmo-K565R in response to Shh stimulation but also resulted in constitutively ciliary accumulation of Smo-3KR. Taken together, these results demonstrate that Shh-induced SUMOylation at K565 promote mSmo ciliary localization by counteracting its ubiquitination at K444/K448.

### SUMOylation of mSmo inhibits its ubiquitination by recruiting USP8

We next asked how SUMOylation of mSmo inhibits its ubiquitination. In *Drosophila*, Smo ubiquitination is counteracted by a deubiquitinase USP8/UBPY, which is recruited to Smo upon SUMOylation (*32, 33, 58*). To determine whether USP8 plays a conserved role in the regulation of mSmo ubiquitination and ciliary trafficking, we first examined whether SUMO-conjugation could stimulate USP8 recruitment to mSmo. Indeed, we found that the mSmo variant fused with SUMO at its C-terminus (Myc-mSmo-SUMO) bound USP8 with increased affinity compared with wild type mSmo (Myc-mSmo) (Fig. S5). Knockdown of USP8 by two independent siRNA (USP8 siRNA-1 and USP8 siRNA-2) diminished ciliary accumulation of Myc-mSmo-SUMO, which can be rescued by adding back a RNAi-insensitive Flag (Fg)-tagged USP8 transgene (Fg-USP8) (Fig. 7A-A”). Shh stimulated the association of Fg-USP8 with Myc-mSmo depending on Hh-induced mSmo SUMOylation because Shh did not increase the binding of Fg-USP8 to Myc-mSmo-K565R (Fig. 7B). Furthermore, Shh-induced ciliary accumulation of Myc-mSmo and pathway activity were diminished by USP8 knockdown, which could be rescued by the expression of Fg-USP8 (Fig. 7C-E). Supporting the notion that Shh inhibited mSmo ubiquitination through recruiting USP8, knockdown of USP8 increased the level of Myc-mSmo ubiquitination in the presence of Shh (Fig. 7F). Taken together, these results demonstrate that Shh-induced SUMOylation of mSmo facilitates the recruitment of USP8, which promotes mSmo ciliary accumulation by counteracting its ubiquitination.

**Figure 7.**
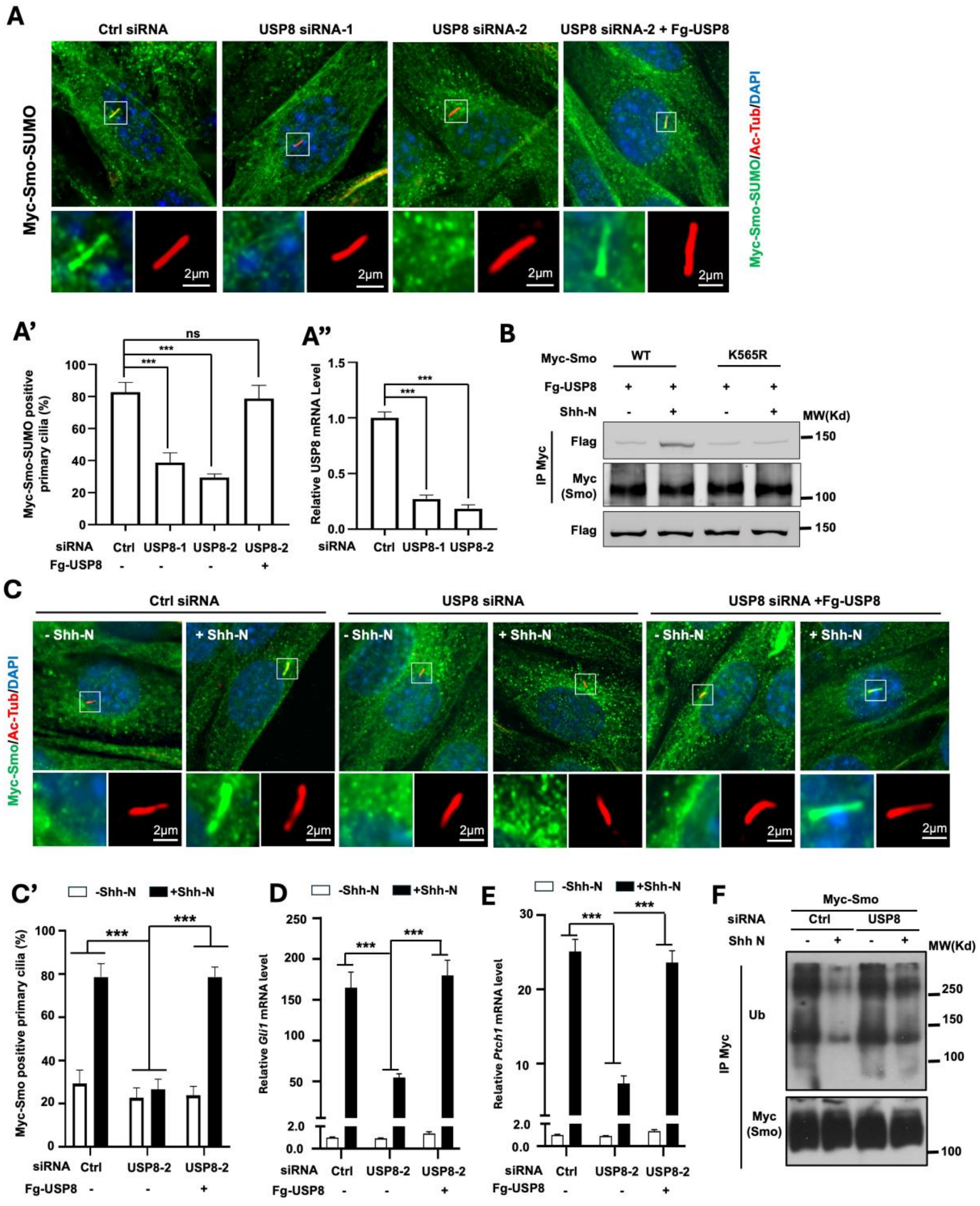
SUMOylation of mSmo promotes its ciliary accumulation by recruiting USP8. (**A-A″**) Representative images (**A**), quantification of Myc-mSmo-SUMO-positive primary cilia (**A′**), and relative USP8 mRNA levels measured by RT-qPCR (**A″**). NIH3T3 cells were treated with control (Ctrl), two independent USP8 siRNAs (siRNA-1 or siRNA-2), or USP8 siRNA-2 rescued with an siRNA-insensitive Flag-tagged USP8 (Fg-USP8). Myc-mSmo-SUMO, primary cilia, and nuclei were visualized by staining for Myc (green), Ac-Tub (red), and DAPI (blue), respectively. *n*=75 cells for each experimental condition were counted. Data are means ± SD from three independent experiments. NS *P ≥ 0.05*, \*\*\**p*<0.001 (one-way ANOVA followed by Dunnett’s multiple-comparisons test). (**B**) Western blot analysis of USP8 bound to mSmo. NIH3T3 cells expressing Fg-USP8 and Myc-mSmo-WT or Myc-mSmo-K565R were treated with or without Shh-N, followed by immunoprecipitation (IP) and immunoblot with the indicated antibodies. (**C, C′**) Representative images (**C**) and quantification (**C′**) of Myc-mSmo positive primary cilia in NIH3T3 cells treated with control, USP8 siRNA-2, or USP8 siRNA-2 rescued with Fg-USP8 in the presence or absence of Shh-N. Myc-mSmo, primary cilia, and nuclei were visualized by staining for Myc (green), Ac-Tub (red), and DAPI (blue), respectively. *n*=75 cells for each experimental condition were analyzed. Data are means ± SD from three independent experiments. ***p<0.001; (two-way ANOVA followed by Dunnett’s multiple-comparisons test). (**D, E**) Relative *Gli1* (**D**) and *Ptch1* (**E)** mRNA levels measured by RT-qPCR in NIH3T3 cells treated with control or USP8 siRNA-2 rescued with or without Fg-USP8 constructs in the presence or absence of Shh-N. Data are means ± SD from three independent experiments. ***p<0.001; (two-way ANOVA followed by Dunnett’s multiple-comparisons test). (**F**) Western blot analysis of mSmo ubiquitination. NIH3T3 cells expressing Myc-mSmo were transfected with control or USP8 siRNA and treated with or without Shh-N. Myc-mSmo was immunoprecipitated with Myc antibody, followed by immunoblotting with either Ub or My antibody.

## Discussion

*Drosophila* and vertebrate Hh pathways diverge significantly as vertebrate Hh signal transduction depends on the primary cilium whereas *Drosophila* Hh signaling occurs in cells without cilia (*82*). Despite this difference, both systems rely on regulated trafficking and activation of Smo to transduce the Hh signal. Here we identify a conserved mechanism in which Fu/Ulk family kinases couple Hh stimulation to Smo SUMOylation to promote Smo cell surface accumulation in *Drosophila* and ciliary accumulation in mammalian cells (Fig. 8). Our findings further reveal how phosphorylation can promote SUMOylation through two complementary mechanisms and how SUMOylation antagonizes ubiquitination-mediated Smo ciliary exit.

**Figure 8.**
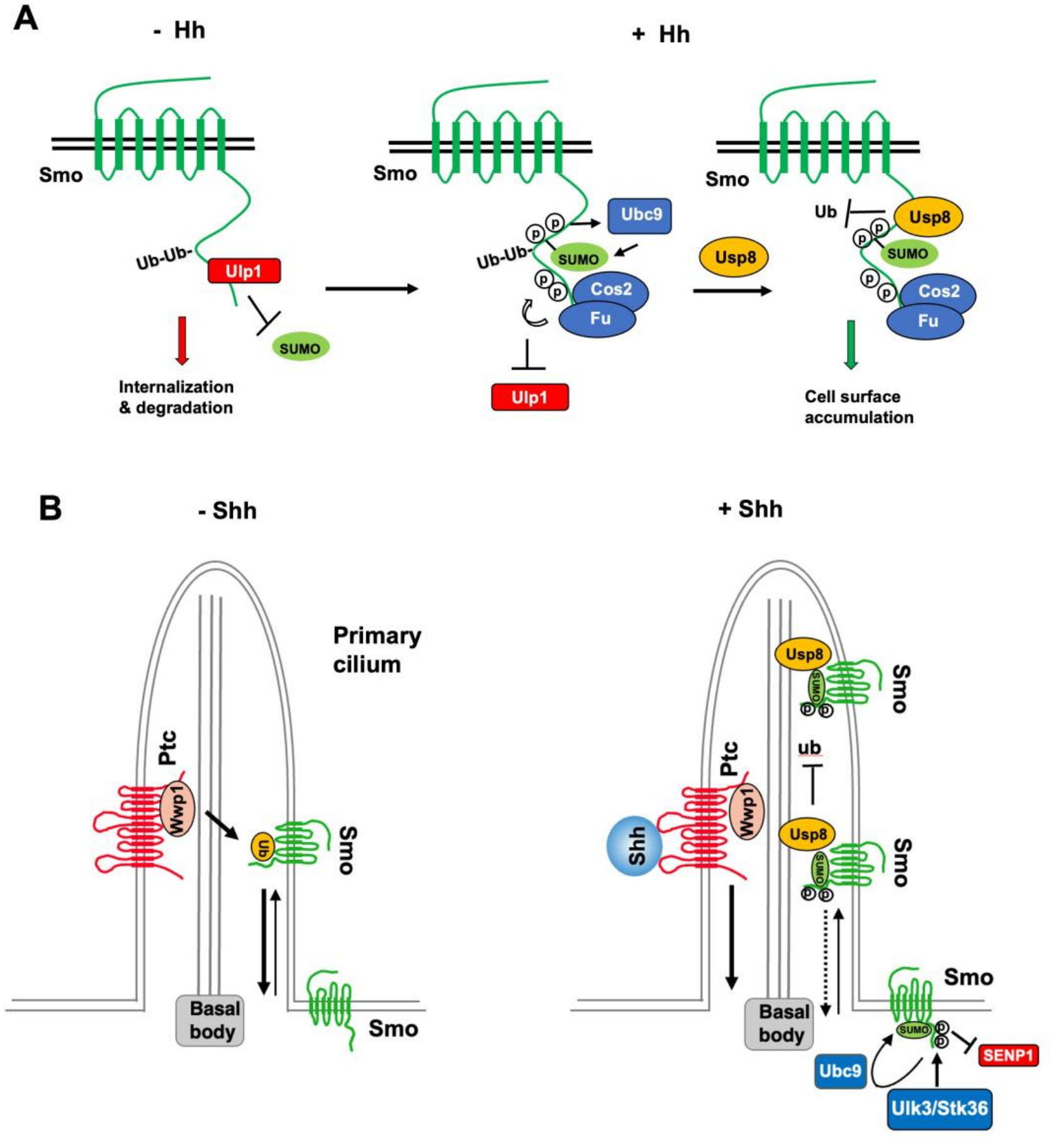
A unified mechanism by which Fu/Ulk family kinases regulate SUMOylation and trafficking of Smo. (**A, B**) In the absence of Hh, ubiquitination of Smo triggers its internalization in *Drosophila* (**A**) or ciliary exit in mammalian cells (**B**). Upon Hh stimulation, Fu/Ulk-mediated phosphorylation of Smo C-terminal intracellular tail induces Smo SUMOylation by dissociating the deSUMOylation enzyme Ulp1/SENP1 and stimulating the SUMO-conjugating enzyme UBC9. SUMOylation of Smo promotes its cell surface accumulation *in Drosophila* (**A**) or ciliary accumulation in mammalian cells (**B**) by recruiting the de-Ubiquitination enzyme USP8 to counteract Smo ubiquitination.

### A conserved role of Fu/Ulk family kinases in Hh-regulated Smo SUMOylation

A major finding of our work is that Hh stimulates Smo SUMOylation through the Fu/Ulk family kinases. In *Drosophila*, depletion of Fu or disruption of Fu kinase activity diminished Hh-induced Smo SUMOylation, whereas a constitutively active Fu promoted Smo SUMOylation even in the absence of Hh. These observations place Fu upstream of Smo SUMOylation and suggest that Hh-induced activation of Fu is a critical step in converting Smo into its SUMOylated state. Importantly, Fu directly phosphorylates multiple sites in the Smo C-terminal tail, including sites that can prime adjacent CK1 phosphorylation events. Mutation of these sites progressively reduced Hh-stimulated Smo SUMOylation and signaling activity, whereas phospho-mimetic substitutions increased basal SUMOylation. These results provide a mechanistic explanation for earlier observations that Fu promotes Smo cell surface accumulation and activity (*62, 63, 65*).

We provide several lines of evidence that mammalian Fu/Ulk family members Ulk3 and Stk36 play a conserved role in mediating Shh-stimulated SUMOylation of mSmo. 1) Shh-stimulated SUMOylation and ciliary accumulation of mSmo were compromised in Ulk3/Stk36 DKO cells, which could be restored by wild-type but not kinase-dead Ulk3/Stk36. 2) Fusion of a SUMO moiety to the C-terminus of mSmo (mSmo-SUMO) restored its ciliary accumulation in Ulk3/Stk36 DKO cells. 3) Ulk3/Stk36 can directly phosphorylate mSmo T557, priming CK1 to phosphorylate S559; and these phosphorylation events promote SUMOylation of mSmo at K565. 4) Conversion of T557/S559 to non-phosphorylated Ala (TSA1) or K565 to Arg (K565R) inhibited Shh-stimulated mSmo SUMOylation, ciliary accumulation, and pathway activation. These findings indicate that although the cellular destinations of activated Smo differ between *Drosophila* and mammals, Fu/Ulk kinase-mediated phosphorylation provides a conserved mechanism to regulate Smo SUMOylation and trafficking, suggesting that the core biochemical mechanisms of Hh signal transduction are more deeply conserved between *Drosophila* and vertebrates than might be inferred from the differential requirement for primary cilia.

Of note, S843 in dSmo and S559 in mSmo are also CK2 phosphorylation consensus sites (S/TXXD/E). Indeed, a previous study showed that CK2 could phosphorylate dSmo S843 *in vitro* and regulate dSmo cell surface expression in wing discs (*72*), raising a possibility that CK2 may act in parallel with the Fu/Ulk family kinases to promote Smo SUMOylation in certain contexts.

### A dual mechanism for phosphorylation-mediated SUMOylation

Our results reveal a dual mechanism by which Fu/Ulk-mediated phosphorylation promotes Smo SUMOylation. First, phosphorylation reduces the association of Smo with the deSUMOylating enzymes. In *Drosophila*, Hh stimulation dissociated Ulp1 from Smo in a Fu-dependent manner, and phosphorylation-deficient Smo mutants failed to efficiently release Ulp1. Conversely, phospho-mimetic Smo variants showed reduced Ulp1 binding even without Hh stimulation. Similarly, Shh promoted dissociation of SENP1 from mSmo, and this effect depended on the T557/S559 phosphorylation cluster. Thus, phosphorylation can increase the level of Smo SUMOylation by limiting access of deSUMOylating enzymes to Smo.

Second, phosphorylation can directly stimulate UBC9-mediated SUMO conjugation at nearby lysine residues. In dSmo, phosphorylation at S843 promoted SUMOylation at K851. In mSmo, phosphorylation at T557/S559 promoted SUMOylation at K565. These arrangements resemble inverted phosphorylation-dependent SUMOylation motifs (IPS) previously identified in Fu/Ulk family members including Fu, Ulk3 and Ulk4, in which phosphorylation located N-terminal to the SUMO acceptor lysine enhances SUMO conjugation (*60, 61*). The identification of such motifs in both dSmo and mSmo suggests that IPS-like elements may represent a broader mechanism by which kinases stimulate SUMOylation of their substrates. This dual mode of regulation, i.e., simultaneous inhibition of deSUMOylation and enhancement of SUMO conjugation, may help generate a robust increase in Smo SUMOylation in response to Hh.

### Opposing regulation of Smo ciliary localization by SUMOylation and ubiquitination

Smo trafficking is controlled by opposing post-translational modifications (PTMs) (*37*). In both *Drosophila* and mammals, ubiquitination promotes Smo removal from the signaling compartment (*79, 80*), whereas SUMOylation favors Smo accumulation at the cell surface or in the primary cilium (*58, 59*). Our results extend this antagonistic relationship to mammalian Smo ciliary trafficking. Shh reduced mSmo ubiquitination, but this reduction was compromised when the Shh-induced SUMO acceptor site K565 was mutated. Conversely, fusion of SUMO to mSmo reduced its ubiquitination. The finding that mutation of K444/K448, major ubiquitination sites in mSmo, restored ciliary localization of the SUMO-deficient K565R mutant indicates that defective ciliary accumulation caused by loss of SUMOylation is largely due to persistent ubiquitination-dependent ciliary exit.

A previous study suggest that Shh inhibits mSmo ubiquitination by removing Ptch1 and an associated E3 ligase WWP1 from the primary cilium (*80*), which may explain why SUMOylation deficient mSmo could still respond to Shh albeit with reduced ciliary accumulation and pathway activity. However, ciliary removal of Ptch1-WWP1 cannot explain the observations that a Ptch1 variant (Ptch1^PY^), which failed to bind WWP1 and other related E3 ligases, could block mSmo ciliary accumulation, and that Shh induced mSmo ciliary accumulation without ciliary exit of Ptch1^PY^ (*83*). Neither does this mechanism explain why SAG, which acts downstream of Ptch1 by directly binding to Smo, induced Smo ciliary accumulation and activation (*84*). Our results suggest that SUMOylation may provide a parallel mechanism that acts in conjunction with E3 inhibition to promote robust Smo ciliary accumulation (Fig. 8). Similar dual mechanism has been proposed for the regulation of dSmo cell surface expression (*37*). In addition, Hh-induced phosphorylation of dSmo by PKA/CK1 inhibits ubiquitination of dSmo by dissociating it from the Smurf/NEDD4 family of E3 ubiquitin ligases (*34*). Because Shh-induced phosphorylation of mSmo by CK1α and GRK2 promote ciliary accumulation of mSmo, and WWP1 belongs to the Smurf/NEDD4 family of E3 ubiquitin ligases (*38*), we speculate that Shh-induced phosphorylation of mSmo by CK1α/GRK2 may inhibit mSmo ubiquitination by restricting its access to WWP1 or other related E3 ligases, a possibility awaits further investigation.

Taken together, our study supports a model in which Hh signaling shifts the balance of Smo modifications from ubiquitination toward SUMOylation. In the absence of ligand, Smo is subject to ubiquitination and removal from the cell surface or primary cilium. Upon Hh stimulation, Fu/Ulk-mediated phosphorylation promotes Smo SUMOylation, which counteracts ubiquitination and stabilizes Smo in the signaling compartment. Such reciprocal regulation may provide an efficient way to tune the amplitude and duration of pathway activation, because changes in SUMOylation and ubiquitination can rapidly alter receptor localization without requiring new protein synthesis. This mechanism may also explain why Fu/Ulk-phosphorylation-deficient or SUMO-deficient Smo variants retain partial activity as these mutants still undergo other activating events and shuttle through the signaling compartment; however, they fail to achieve optimal pathway activation because ubiquitination-dependent removal prevents their accumulation at the active sites.

### Sumoylation of mSmo promotes its ciliary localization by recruiting USP8

We identify USP8 as a key effector that links mSmo SUMOylation to reduced ubiquitination and enhanced ciliary accumulation. SUMO fusion increased the association of mSmo with USP8 whereas the SUMO-deficient K565R mutation impaired Shh-induced USP8 recruitment. USP8 knockdown reduced Shh-induced mSmo ciliary accumulation and pathway activity, and increased mSmo ubiquitination in the presence of Shh. These results suggest that Shh-induced SUMOylation promotes USP8 association with mSmo, allowing USP8 to remove ubiquitin from mSmo and thereby prevent its ciliary exit.

The involvement of USP8 also highlights a conserved strategy by which SUMOylation regulates Smo trafficking. In *Drosophila*, SUMOylation recruits USP8/UBPY to antagonize Smo ubiquitination and promote cell surface accumulation; in mammalian cells, SUMOylation similarly recruits USP8 to stabilize mSmo in the primary cilium. Therefore, although the signaling compartment differs between the two systems, SUMO-dependent recruitment of a deubiquitinase appears to be a shared mechanism for preserving activated Smo at the appropriate signaling compartments. Gain-of-function *USP8* mutations have been attributed to Cushing’s disease, also known as adrenocorticotropic hormone (ACTH)-secreting pituitary adenomas (PAs) that cause excess cortisol production (*85, 86*). Because activation of Shh pathway induces ACTH secretion (*87, 88*). Our finding that USP8 promotes mSmo ciliary accumulation and Shh pathway activation raises an interesting possibility that elevated Shh pathway activation may contribute to the disease symptom caused by *USP8* mutations.

The role of SUMOylation in receptor/membrane protein trafficking and the underlying regulatory mechanism we uncover may extend beyond Smo. A previous study revealed that SUMOylation of adenylyl cyclase 3 (AC3), a ciliary membrane protein important for odorant signaling, regulates its ciliary localization (*89*), implying that the SUMO pathway may broadly control the trafficking of ciliary transmembrane proteins. A recent study has demonstrated that ubiquitinated membrane proteins including Smo are retrieved from cilia through a conserved mechanism (*90*); therefore, we speculate that the antagonistic relationship between SUMOylation and ubiquitination may extend to the regulation of ciliary trafficking of other membrane proteins.

In summary, our study establishes Fu/Ulk family kinases as conserved regulators of Smo SUMOylation and trafficking. In response to Hh, Fu/Ulk-mediated phosphorylation promotes SUMOylation of Smo by both disengaging deSUMOylating enzymes and stimulating SUMO conjugation at IPS motifs. SUMOylated Smo then recruits USP8 to antagonize ubiquitination-dependent removal from the cell surface or primary cilium, enabling optimal pathway activation. Our findings integrate three major classes of PTM, phosphorylation, SUMOylation, and ubiquitination, into a unified mechanism for controlling Smo localization and activity in both *Drosophila* and mammalian cells. Given the importance of Hh signaling in development and disease, the enzymes that regulate Smo PTM may provide new opportunities for modulating Hh signaling output.

## Materials and Methods

### Fly stocks and transgenes

*smo^3^* is a null allele of *smo* (*10*). For making *Drosophila* Smo expressing constructs *Myc-Smo-2SA*, the corresponding coding sequences were subcloned between *NotI* and *XhoI* sites in a modified *pUAST* vector with an *attB* sequence inserted upstream and six tandem Myc tags inserted downstream of the *UAS* sites (*64, 91*). Point mutations in different sites in this study were generated using PCR-based site-directed mutagenesis. *Myc-Smo-2C-SA/SD*, *Myc-Smo-3C-SA/SD*, *Myc-Smo-4C-SA/SD, Myc-Smo-2SD, Myc-Smo-S843D*, *CFP-Smo-4C-SA and HA-Ulp1-SD* were subcloned into the *pUAST* vector using *Not I* and *Kpn I* sites. For making mammalian expressing constructs, *Myc-mSmo-TA1, Myc-mSmo-TSA1, Myc-mSmo-TSA2, Myc-mSmo-2TSA, Myc-mSmo-K565R, Myc-mSmo-2KR, Myc-mSmo-3KR* and *Flag-USP8* were subcloned into the FUXW vector using *EcoRI* and *BamHI* sites. The coding sequence of USP8 was generated by GenScript USA Inc with mismatch in the sequence targeted by USP-8 siRNA-2. All the GST-fusion proteins were subcloned into the *pGEX-4T-1* using *EcoRI* and *XhoI* sites. The Myc-Smo-CLII-SA/SD and Myc-Smo-K851R were described previously (*31, 58*). The *phiC31* integration system was used to generate Smo transgenes into the *75B1 attP* locus (*64, 73*).

### Cell culture transfection and infection

S2 cells were cultured in Schneider’s *Drosophila* Medium (Gibco) containing 10% fetal bovine serum (Gibco), 1% penicillin (100 U/ml; Gibco), and 1%streptomycin (100 mg/ml; Gibco) at 24°C. Cl8 cells were cultured in Shields and Sang M3 Insect Medium (Sigma) with 2.5% fetal bovine serum (Gibco), 2.5% fly extract (1645670; DGRC), insulin (0.125 IU/ml; 0.5 mg/ml) (Sigma), penicillin (100 U/ml; Gibco), and streptomycin (100 mg/ml; Gibco) at 24°C. The 293T cells and *Smo-/-* MEFs (kindly provided by Dr. Xiaochun Li) were cultured in DMEM (Millipore Sigma) containing 10% FBS (Gibco) and 1% penicillin/streptomycin (Gibco). The NIH3T3 cells and were cultured in DMEM (Millipore Sigma) containing 10% Bovine Calf Serum-Iron Fortified (Millipore Sigma) and 1% penicillin/streptomycin (Gibco). Transfection of S2 cells was performed using Calcium Phosphate Transfection Kit (Specialty Media) following the instructions of the manufacturer. HEK293T cells were transfected with lentiviral plasmid, *FUXW* expression vectors, together with packaging vectors *psPAX2* and *pMD2.G*. After 48 hours, the medium was collected, filtered and added to pre-seeded NIH 3T3 or the *smo-/-* MEF cells. The resultant lentiviral transduced cell lines were frozen for future analysis. The transfection for mammalian cells was carried out by using Polyjet *in vitro* DNA transfection kit (SignaGen). 24 hours post transfection, the cells were starved in serum-free medium (0.5% BCS) for 12 hours to allow ciliation. The recombinant human Shh N-terminal fragment (R&D systems Cat #8908-SH-005) was added to the same low serum medium at the final concentrate 1ng/ml for 12 hours or overnight.

### Immunostaining, Coimmunoprecipitation and Western blot analysis

Immunostaining for CFP-Smo-WT, CFP-Smo-4C-SA or Myc-mSmo-WT, Myc-mSmo-SUMO, Myc-mSmo-TSA1, Myc-mSmo-K565R/2KR/3KR was performed as previously described (*38, 58*). Nikon AXR system was employed to take image. For quantification of Smo-positive ciliary, 75 cells were randomly selected and calculated from three independent experiments. For Co-immunoprecipitation assay, the cells were washed twice with PBS and then lysed on ice for 10 min with lysis buffer containing 1 M Tris pH 8.0, 5 M NaCl, 1 M NaF, 0.1 M Na3VO4, 1% IGEPAL CA-630 (Millipore Sigma), 10% glycerol, and 0.5 M EDTA (pH 8.0) after transfection for 48 hours. Cell lysates were incubated with recombinant protein G-Sepharose 4B beads (Thermo Fisher Scientific) for 1 hour at 4°C to eliminate non-specific binding proteins. After removal of the protein G beads by centrifugation, the cleared lysates were incubated with Myc (HA or Flag) antibody for 4 hours or overnight. Protein complexes were collected by incubation with protein G Sepharose beads for 1 hour at 4°C, followed by centrifugation.

Immunoprecipitants were washed three times for 5 min each with lysis buffer and separated on SDS-PAGE. Western blot was performed using standard protocol. Western blot quantification was carried out by employing fluorogenic secondary antibody (IRDye 680LT goat anti-mouse: 926-68020 or goat anti-rabbit: 926-68021), and the blot was scanned and quantified with an Odyssey CLx imaging system (LI-COR). The antibodies used in this study were as follows: mouse anti-acetylated tubulin (Sigma; #T7451; staining 1:1000), mouse anti-Myc (Santa Cruz, 9E10; 1:1000), mouse anti-Flag (Sigma, M2; 1:5000), mouse anti-HA (Santa Cruz, F7; 1:1000), mouse anti-Ubiquitin (Santa Cruz, P4D1; 1:1000), mouse anti-SmoN (DSHB; staining 1:100), mouse anti-En (DSHB), rabbit anti-Myc antibody (Abcam Ab9106; staining 1:2000), rabbit anti-GFP (Life Technologies), and rat anti-Ci (2A1; DSHB).

### *In vitro* kinase assay

*In vitro* kinase assay was carried out by incubating 25 μl of reaction mixtures containing 150 mM Tris–HCl (pH 7.5), 0.2 mM Mg^2+/^ATP, 1 μg of purified GST-Smo fusion proteins, together with appropriate amount of kinase for 30 min at 30°C. The reaction was terminated by adding 2× SDS loading buffer. The resultant samples were load on SDS–PAGE and subjected to the pIMAGO phospho-protein detection kit with the fluor-680 (Millipore Sigma) detection kit and LICOR Odyssey platform for Western blot analyses of phosphorylated proteins (Millipore Sigma). Flag-CC-Fu-EE, Flag-CC-Fu-KR, Flag-FuN-EE, and Flag-Fu-GV were purified from insect cells as described previously (*92*). HA-Ulk3 was immunopurified from HEK293 cells. Recombinant CK1 was purchased from Abcam (ab102102).

### Sumoylation and Ubiquitination assays

SUMOylation assays were carried out based on the protocol described previously (*93*). S2 or NIH3T3 cells were transfected with Smo variants plus HA-SUMO or Fg-SUMO for 48 hours and treated with 50 μM MG132 (Calbiochem) for 4 hours before harvesting the cells. Cells were then lysed for 5 minutes in the lysis buffer containing 50 mM Tri-HCl pH 7.5, 150mM NaCl, 0.5% sodium deoxycholate, 3mM sodium orthovanadate, 100mM NaF, 0.5 mM EDTA, 1 mM DTT, with 20 mM N-ethylmaleimide (NEM) to inhibit de-SUMOylation. SDS was added to the lysates to a final concentration of 1% and the lysates were incubated for 5 min at 100°C. After 10-fold dilution with cell lysis buffer and boil for 3-5 min, the lysates were cool down and mixed with 1ml cold lysis buffer and subjected to immunoprecipitation and western blot analysis. For the *in vitro* SUMOylation assay, the *Drosophila* or mammalian GST-Smo fusion proteins were initially incubated with purified catalytic active (EE) or inactive (GV) form of FuN (aa1-305) or Ulk3 at 30 °C for 30 mins. After *in vitro* phosphorylation, the products were further subjective to *in vitro* SUMOylation using SUMOylation Assay Kit (Abcam: ab139470) following manufacturer’s instructions. The resultant samples were analyzed by western blot using GST antibody. Ubiquitination assays were carried out based on the protocol described previously (*32*). Briefly, cells subjective to ubiquitination assay were collected and re-suspended with cell lysis buffer. After 5 minutes incubation at 4°C, cell debris were removed by high-speed centrifugation, and 225 µl supernatant was mixed with 25µl 10% SDS and boiled for 3 minutes. After the addition of 1ml of cold cell lysis buffer, the resulting mixture was further immunoprecipitated with Myc antibody and analyzed by western blot using Ub antibody.

### RNA interference

The dsRNAs were generated using the MEGAscript High Yield Transcription Kit (Ambion: AM1334). The following primers were used for generating the dsRNA targeting Smo (5′ UTR: 5′-GAATTAATACGACTCACTATAGGGAGAGTCGCACATTTGTTGCTTCAG-3′ and 5′-GAATTAATACGACTCACTATAGGGAGACCGCTTATAAAAATCATTAAA-3′). Fu (5′-GAATTAATACGACTCACTATAGGGAGATGTTGAGCATCTTGAGACC-3′ and 5′-GAATTAATACGACTCACTATAGGGAGAGACCCAAGCGAACAGAGAAG-3′). USP8-siRNA#1:5′-CCAAGUUUCUUGAUCCAAUTT-3′; USP8-siRNA#2: 5′-GCAGGAUUAUUAUCUUUCATT-3′). The dsRNA targeting Smo 5’ UTR or Fu has been previously described (*19*). Fu dsRNA targets the coding sequence between aa 324-434. The dsRNA targeting the coding sequence of GFP was used as a negative control.

### Dual-luciferase assay

Dual-luciferase activity was measured with Dual-Luciferase Reporter Assay System (Promega: E1910) according to the manufacturer’s instruction. Briefly, Cl8 cells were treated with corresponding dsRNA in serum-free culture medium for 8 hours at 24°C, then fetal bovine serum was added to a final concentration of 2.5%. Cells were cultured for 16 hours in 12-well plate at the concentration of 1× 10^6^/ml, and each well was transfected with 0.5 μg of *ptc-Luc* reporter construct, 25 ng of *RL-Pol III Renilla* construct, and 0.5 μg each of the other constructs. The cells were collected 48 hours after the transfection. For *Gli-luc reporter* assay, NIH 3T3 cells were seeded in 12-well plate and transfected with 0.4 μg of *8XGli1-Luc* reporter construct and 0.1 μg of *PRL-SV40 Renilla* construct, together with 0.5 μg each of other constructs. Each sample was measured in triplicate using dual-luciferase reporter assay system (Promega) and FLUOstar OPTIMA (BMG Labtech). For the Hh treatment, 24 hours after transfection, the medium was replaced with or without Hh-conditioned medium, and cells were incubated for 24 hours before harvest.

### Quantification and statistical analysis

All experiments were carried out independently multiple times as described in figure legends. All quantification data were analyzed by two-tailed Student’s t-test or two-way ANOVA followed by Tukey’s multiple-comparisons test, or two-way ANOVA followed by Dunnett’s multiple-comparisons test as described in figure legends. P-values are described in figure legends.

## Acknowledgement

We thank Dr. Xiaochun Li for *Smo-/-* MEF cells, Bloomington fly stock center for fly stocks, and DSHB for antibodies.

## Author contributions

Conceptualization: JJ

Methodology: MZ, YH, JJ

Investigation: MZ, YH, BW

Visualization: MZ, YH

Funding acquisition: JJ

Project administration: JJ

Supervision: JJ

Writing – original draft: MZ, JJ

Writing – review & editing: MZ, JJ

## Data and materials availability

All data are available in the main text or the supplementary materials.

---

**Figure S1.**
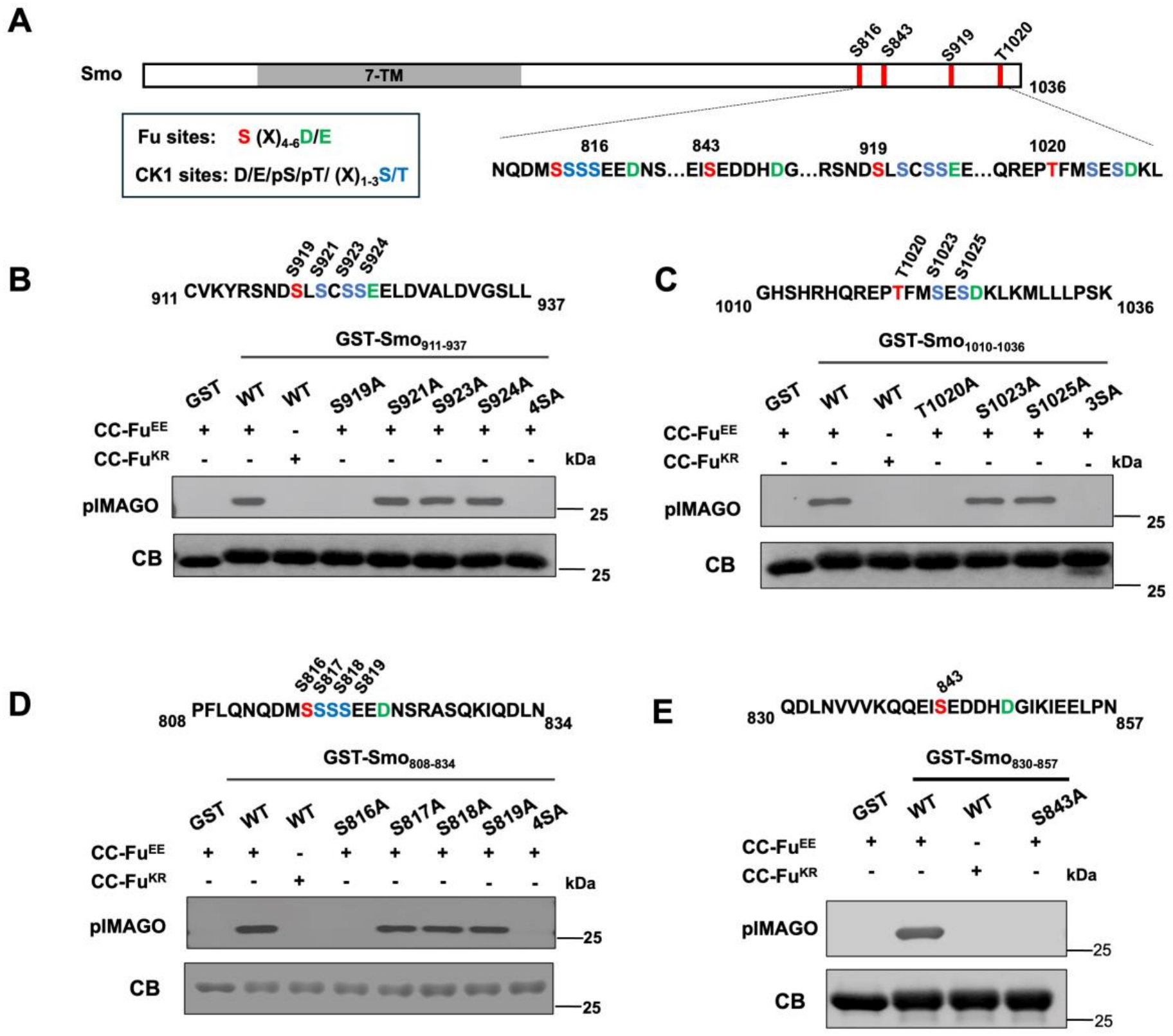
Fu directly phosphorylates multiple sites in Smo C-terminal tail. (**A**) Schematic diagram of *Drosophila* Smo showing the four putative Fu phosphorylation sites and the adjacent CK1 sites in its C-terminal tail. The amino acid sequences surrounding S816, S843, S919, and T1020 are shown. Fu and CK1 sites are indicated in red and blue, respectively. (**B–E**) *In vitro* kinase assays using the constitutively active (CC-Fu-EE) or kinase-dead Fu (CC-Fu-KR) as kinase and the indicated GST-tagged Smo C-terminal fragments as substrates. Wild-type GST-Smo and GST-Smo variants containing individual or combined S/T to A substitutions surrounding S919 (**B**), T1020 (**C**), S816 (**D**), or S843 (**E**) were used to identify the residues directly phosphorylated by Fu. The amounts of GST fusion proteins were determined by Coomassie blue (CB) staining and phosphorylation was determined by the pIMAGO system.

**Figure S2.**
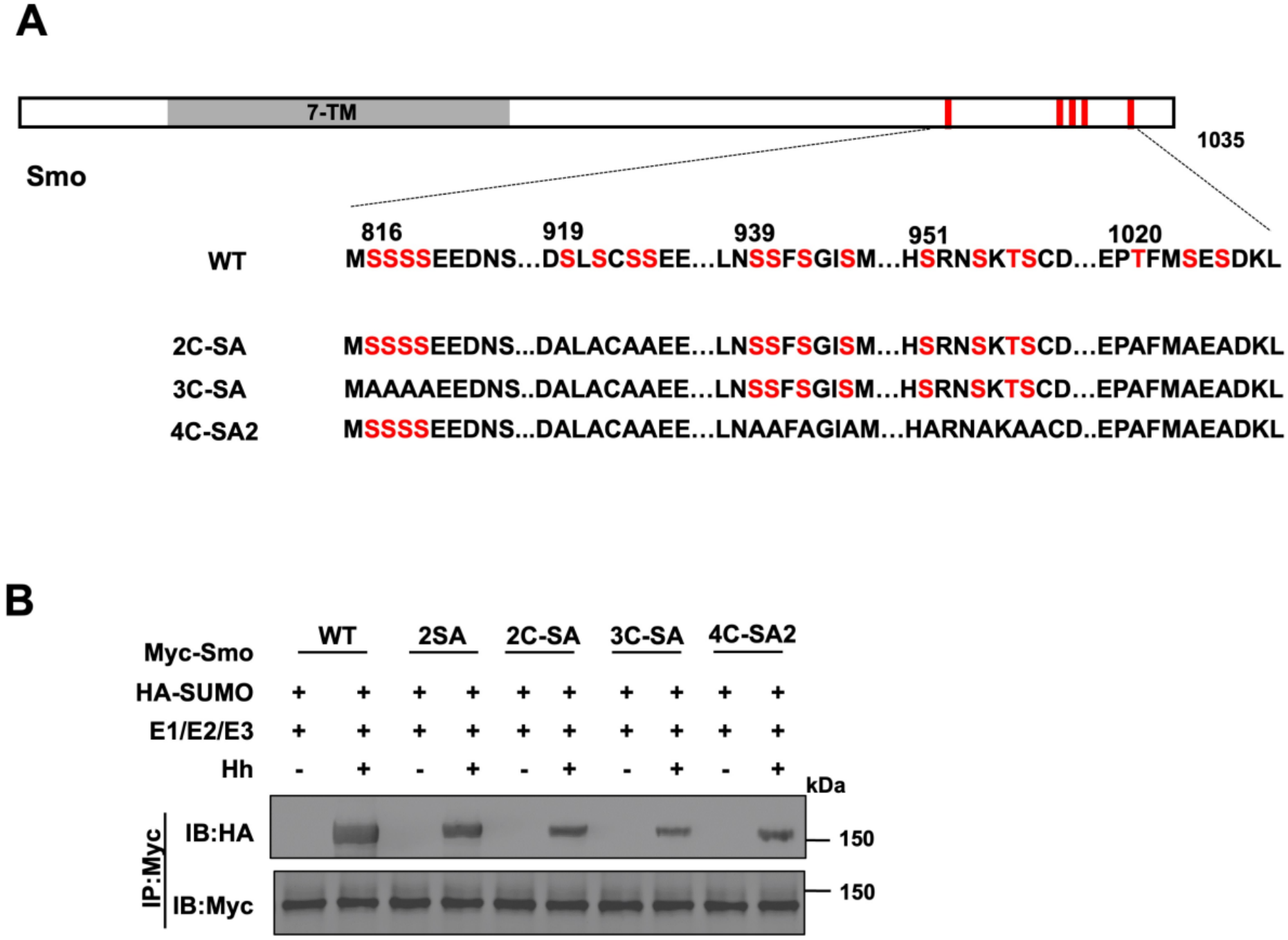
Mutation of additional putative phosphorylation sites does not affect Hh-induced Smo SUMOylation. (**A**) Schematic diagram of *Drosophila* Smo with putative phosphorylation clusters and amino acid substitutions shown for the indicated Smo variants. The positions of the putative phosphorylation clusters are indicated in red. (**B**) Western blot analysis of SUMOylation of wild-type Myc-Smo (WT) and the indicated Smo variants in S2 cells cotransfected with the SUMO E1, E2, and E3 enzymes and treated with or without Hh-conditioned medium.

**Figure S3.**
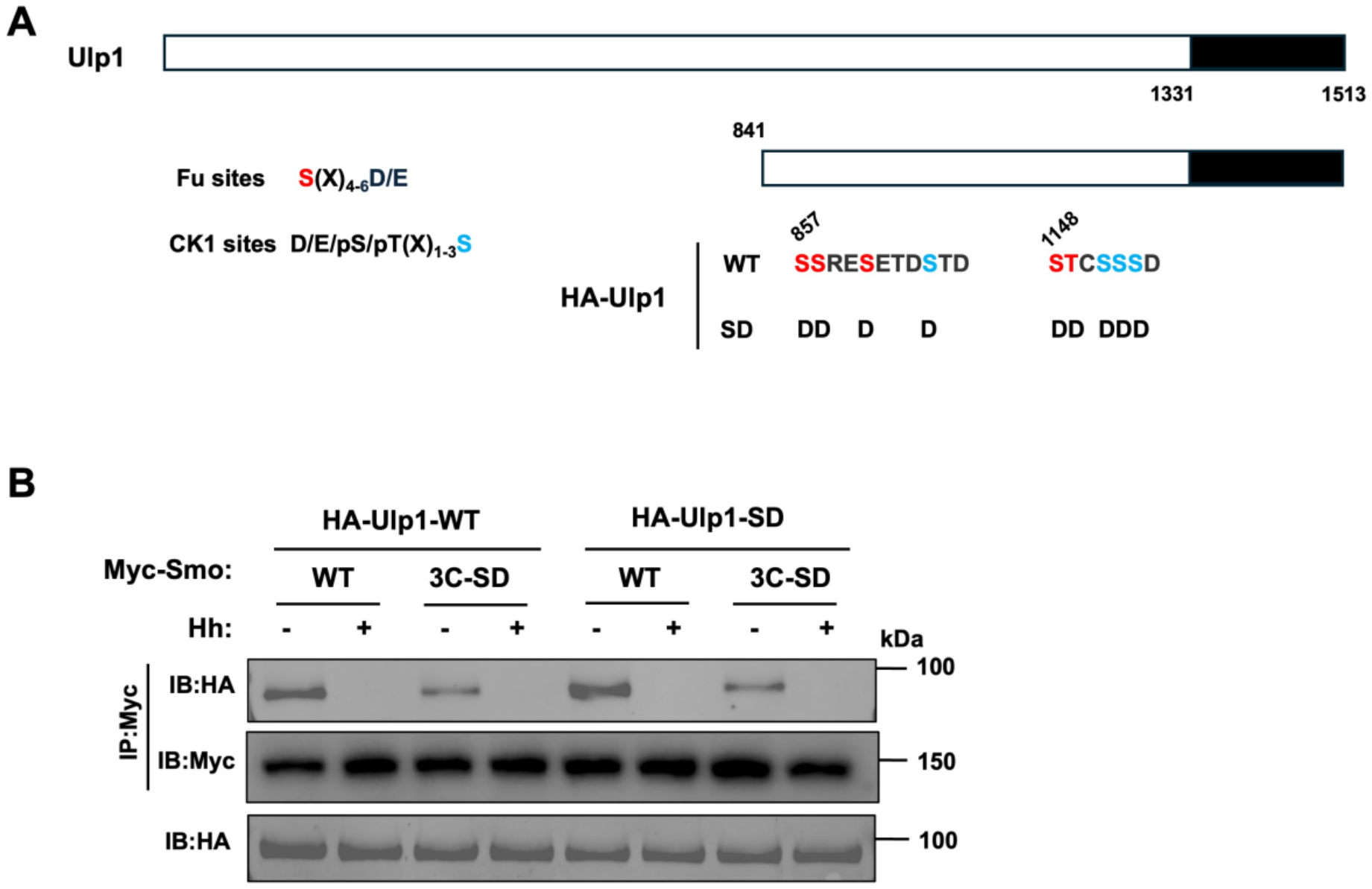
Phospho-mimetic substitutions of putative Fu/CK1 sites in Ulp1 did not affect its binding to Smo. (**A**) Schematic diagrams of full-length Drosophila Ulp1 and a truncated HA-Ulp1 construct used in this study. The C-terminal catalytic domain is shown in black. The amino acid sequences surrounding the putative Fu/CK1 phosphorylation sites in Ulp1 are shown. Fu and CK1 sites are indicated in red and blue, respectively, and the corresponding S/T to D substitutions in HA-Ulp1-SD are indicated. (**B**) Western blot analysis of HA-Ulp1-WT or HA-Ulp1-SD bound to Myc-Smo-WT or Myc-Smo-3C-SD in S2 cells.

**Figure S4.**
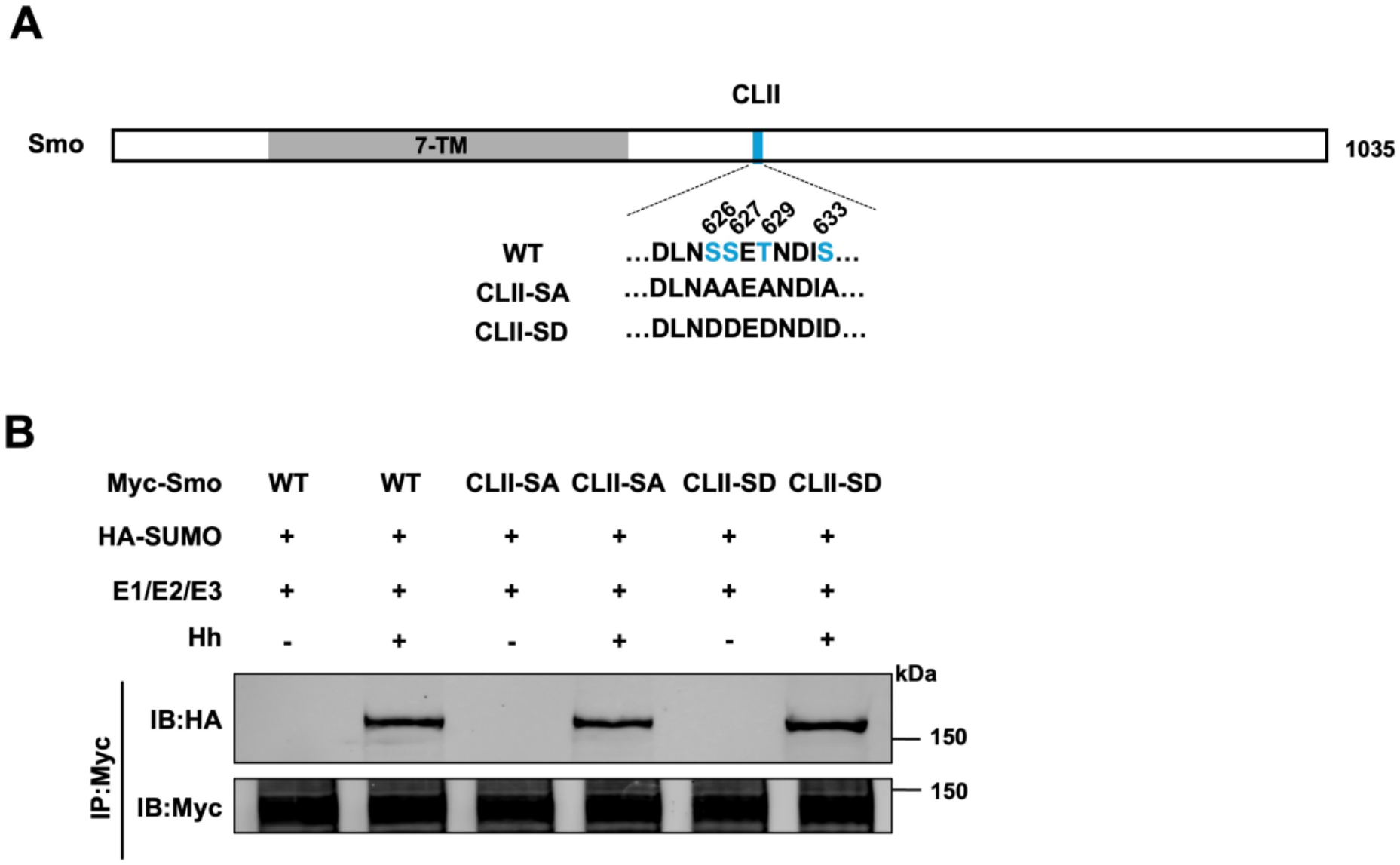
The cluster II phosphorylation sites in Smo are dispensable for its Hh-induced SUMOylation. (A) Schematic diagram of *Drosophila* Smo showing the cluster II (CLII) phosphorylation sties in its C-terminal intracellular tail. The amino acid sequence of CLII and the S/T to A or S/T to D substitutions are indicated. (**B**) Western blot analysis of Hh-induced SUMOylation of Myc-Smo-WT, Myc-Smo-CLII-SA, or Myc-Smo-CLII-SD in S2 cells co-transfected with HA-SUMO and E1/E2/E3 and treated with or without Hh conditioned medium.

**Figure S5.**
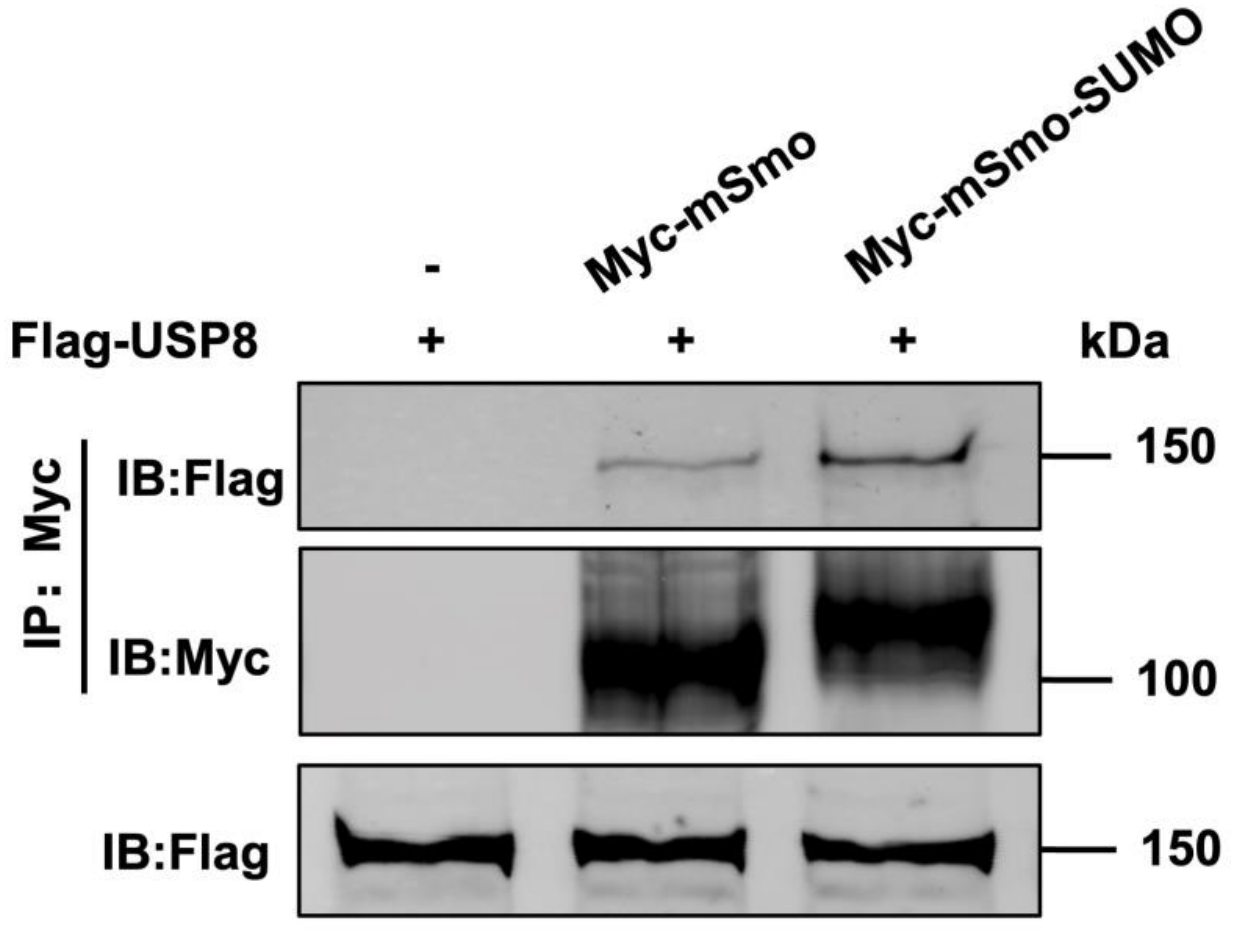
Fusion of SUMO to mSmo enhances its association with USP8. (A) Western blot analysis of Flag-USP8 bound to Myc-mSmo-WT or Myc-mSmo-SUMO. Cells were transfected with Flag-USP8 alone or together with Myc-mSmo or a Myc-mSmo-SUMO fusion construct, followed by immunoprecipitation (IP) and immunoblot (IB) with the indicated antibodies.

